# Muribaculaceae colonize complex gut microbiotas and reshape host-microbiota interactions

**DOI:** 10.64898/2026.12.16.774059

**Authors:** Deanna M Pepin, Sarah J Popple, Apsara Srinivas, Madilyn B Portas, Jerry Y He, Claire Sie, Giselle McCallum, Jung Hee Seo, Hans Ghezzi, Erin O.Y. Wong, Caroline Ganobis, Katharine M Ng, Emma Allen-Vercoe, William W Navarre, Carolina Tropini, Lisa C Osborne

## Abstract

The bacterial family Muribaculaceae (previously known as S24-7) is a highly conserved member of the microbiome across warm-blooded animals, yet its functional characterization remains incomplete. Here, we report culturing conditions and genomic annotation of 19 isolated Muribaculaceae strains, and the impact of colonization by 16 representative isolates on murine microbiota composition and function, intestinal mucus, and immune homeostasis *in vivo*. Our data indicate a role for Muribaculaceae colonization in short-chain fatty acid metabolism, identify Muribaculaceae as a key contributor to colonic mucosal homeostasis. Further, genetically distinct Muribaculaceae clusters were bound by fecal IgA binding with differing probabilities, indicating specific immune recognition. Despite these observations, the effects of colonization on immune homeostasis were limited. Collectively, these novel insights into host-Muribaculaceae interactions demonstrate the potential of MB as a model for bacterial engraftment in complex microbial communities.

## Introduction

Muribaculaceae (MB), previously known as S24-7, is a highly prevalent family within the gut microbiota of warm-blooded animals and was identified in the Earth Microbiome Project as the bacterial family most specific to the animal proximal gut^1^. Despite its widespread prevalence and substantial functional diversity^2–4^, this family remained largely uncultured until recently, and a limited number of culturable isolates were available for characterization. While we and others have begun to isolate multiple strains from this family^5–10^, the consequences of intestinal MB colonization remain poorly understood.

Emerging studies suggest that MB may play an important role in shaping microbiome structure and function. Seminal work demonstrated that MB is a dominant driver of microbiome replacement and community structure in mouse models^11^, while its depletion has been associated with altered disease trajectories in mouse models of type 1 diabetes and colitis^12–14^. Building on this, we previously showed that osmotic diarrhea disrupts the colonic environment and leads to the loss of MB despite its high baseline abundance, concurrent with the expansion of opportunistic taxa^6^. We further demonstrated that this loss is driven by a high sensitivity of MB to increased intestinal osmolality, distinguishing it from other commensal taxa and pathogens^6^. This phenomenon is conserved across humanized and conventional mouse microbiota models, underscoring its generalizability^6,15,16^. Notably, once the osmotic stress was removed, exposure to MB-containing microbiotas was sufficient for MB re-establishment^6^. Together, these findings position MB as a dominant commensal lineage that can be selectively depleted or introduced *in vivo*, providing a rare opportunity to directly interrogate the mechanisms governing colonization, persistence, and host interaction.

Previous genomic analyses of uncultured MB have predicted an extensive repertoire of carbohydrate-active enzymes (CAZymes), suggesting a prominent role in the degradation of microbiota-accessible carbohydrates and host-derived glycans^2^. These metabolic activities are central to microbiome–host interactions: fermentation of complex carbohydrates produces short-chain fatty acids (SCFAs), which serve as key energy sources for colonocytes and are potent modifiers of immune cell function^17–20^, while the catabolism of host-derived glycans can directly influence the structure and integrity of the intestinal mucus layer^21^. Consistent with these predicted metabolic capabilities, MB is hypothesized to occupy a central role in nutrient processing and maintenance of the mucosal environment within the gut ecosystem^22^. Despite these predictions, the physiological consequences of MB metabolic activity on SCFA production, mucus organization, and downstream host responses have not been directly tested *in vivo*, leaving a substantial gap between genomic prediction and functional validation.

Beyond their metabolic activity, commensal microbes actively regulate tonic signaling through innate immune receptors and shape local and extra-intestinal immune homeostasis and response to infectious or inflammatory challenge^23–27^. The specificity of microbiota-immune interactions are exemplified in seminal studies demonstrating that colonization with segmented filamentous bacteria (SFB) or Clostridia strains promote the differentiation and function of CD4^+^ T helper 17 (Th17) cells and T regulatory (Treg) cells, respectively^28–30^. The consequences of MB colonization on immune homeostasis remain incompletely defined. An elevated relative abundance of MB has been associated with protection in mouse models of type 1 diabetes and dextran sodium sulfate (DSS)-induced colitis has led to suggestions that MB colonization may restrict inflammation^12–14^.

However, more recent studies examining how colonization with specific MB taxa influences murine models of bacterial infection suggest more context specific effects on immunity. Specifically, MB colonization led to an expanded population of gastric type 2 innate lymphoid cells (ILC2) that protected against *Helicobacter pylori* ^31^, degradation of mucosal IgA and enhanced susceptibility to *Salmonella*^10^, and a predisposition to hyperinflammation, morbidity, and mortality in a sepsis model^32^. Thus, we sought to determine how MB colonization within a complex pre-existing microbiota influences steady-state immune homeostasis.

The relevance of MB to human biology remains unclear, in part due to its low prevalence in industrialized populations^5^. In contrast, its high prevalence in traditional Indigenous populations across the globe suggests that MB represents a member of the “vanishing taxa” that co-evolved with humans and may have been depleted only recently^33–35^, potentially as a consequence of processed foods, reduced microbiota-accessible carbohydrates, and increased exposure to antibiotics and other environmental perturbations^36^. These observations raise the possibility that MB contributes to conserved host–microbe interactions that are not captured in industrialized microbiomes.

Here, we report several findings that advance our understanding of how MB shapes host physiology in a mouse model. First, we optimized culture conditions for 19 candidate strains from this family and performed whole-genome sequencing (WGS), substantially expanding the currently limited collection of genomically characterized MB strains. Next, we established a tractable model to assess the impact of MB presence or absence in a complex microbiota from birth or following colonization in adulthood. Demonstrating the value of this *in vivo* model system, our data support a role for MB in SCFA metabolism through both direct and indirect mechanisms, the latter of which may rely on MB-mediated support of butyrate-producing members within the intestinal ecosystem. We further demonstrate that colonization with MB leads to increased colonic mucus thickness and organization, and that MB-deficiency is associated with a thin, poorly organized mucus layer. Furthermore, most innate and adaptive immune cell populations, including CD4^+^ T helper subsets, in gastrointestinal lymphoid-associated tissues (GALT) were unaffected by MB colonization status, except for a transient expansion of ILC2s and germinal center B cells following MB introduction. Immune sensing of MB elicited a robust MB-specific IgA response, and we identified differential probabilities of fecal IgA binding in genomically distinct clusters of MB isolates. Collectively, these findings establish MB as a key contributor to intestinal physiology with a limited inflammatory footprint, providing a framework for mechanistic determination of how dominant commensals integrate into complex microbial ecosystems while preserving host immune homeostasis.

## Results

### Cultured Muribaculaceae isolates bridge a gap between metagenomic prediction and *in vivo* testing

To test MB function directly, rather than inferring it from taxonomic association and metagenome-based prediction, we assembled a library of 19 culturable mouse-derived MB isolates comprising strains from previous studies^8,37^, as well as novel strains reported here (Key Resource Table, **Supplemental Table 1** (**S1**)). This collection was used to generate an experimentally tractable consortium for evaluation *in silico*, *in vitro* and *in vivo* (**Fig. 1A**). We first evaluated growth parameters of these isolates across multiple media to optimize culture conditions (Methods, **Table S2**). To define the extent to which our cultured collection captures biologically meaningful diversity within MB, we retrieved whole genomes for n=7 strains from NCBI and conducted WGS on the remaining (n=12) isolates (**Table S1**). Average nucleotide identity (ANI) analysis revealed that all 19 isolates were distantly related to one another, sharing <93.8% identity over <9.6% coverage (**Fig. 1B**). Sixteen (16) of the 19 genomes formed six groups of closely related isolates (n = 2–5) sharing ≥98.3% identity over ≥74% coverage while three isolates (MI-FAA7, MC-FP8 and MI-GAM7) had no close relative within the collection, indicating that the collection captures substantial intra- and interspecies diversity within a relatively constrained phylogenetic space (**Fig. 1B**). Phylogenetic reconstruction further supported this relationship, revealing dense clustering with high bootstrap support at key nodes and resolving the 19 isolates into nine distinct species-level clusters comprised of one to five isolates each (**Fig. S1A**), consistent with ANI-based species definitions. Comparison with reference genomes identified Barnesiellaceae as the closest phylogenetic neighbour to the 19 MB isolates characterized in this study (**Fig. S1B**).

**Figure 1:**
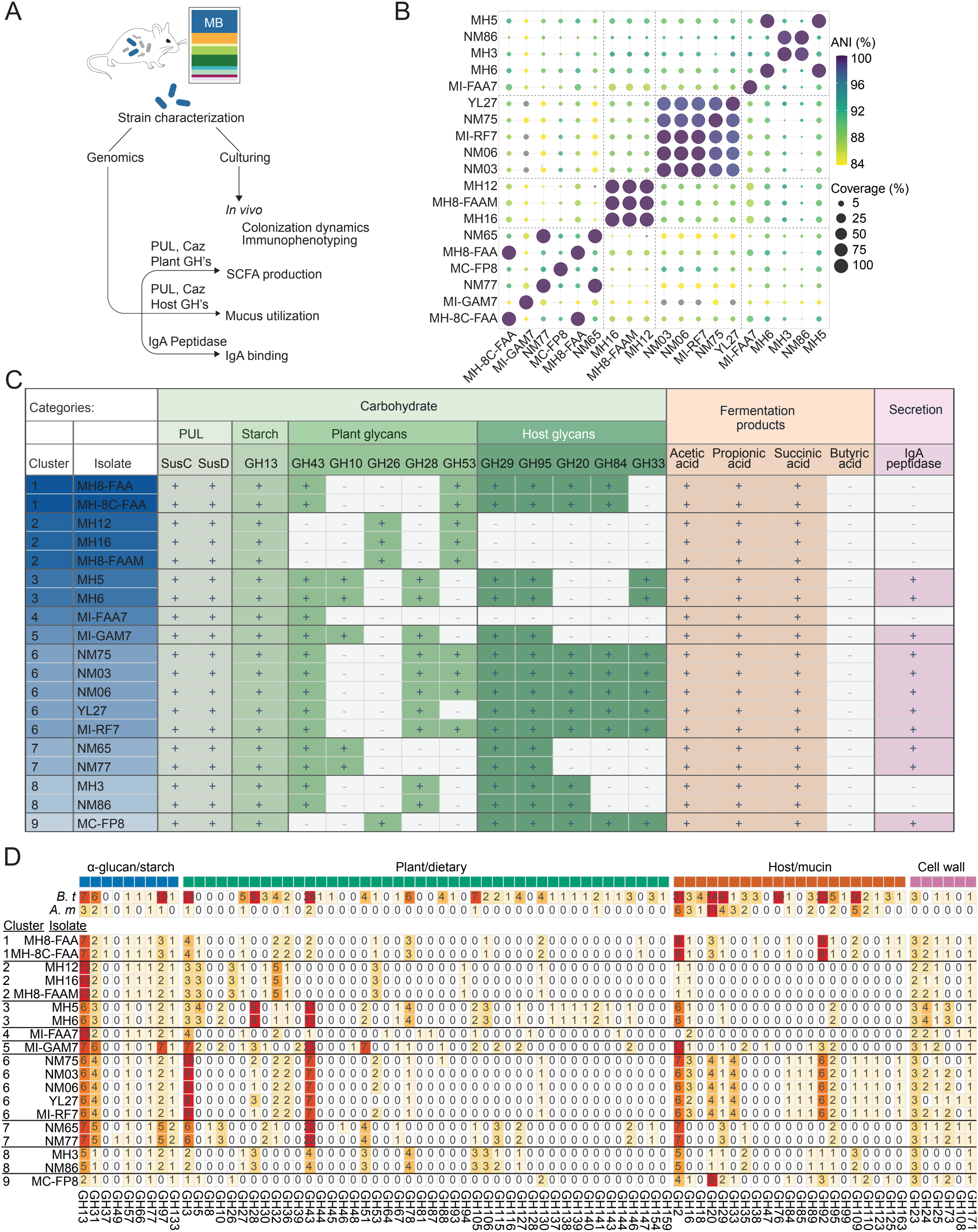
Cultured Muribaculaceae (MB) isolates share a conserved metabolic framework while exhibiting functional diversification in carbohydrate utilization and host interaction pathways. (A) Overview of the genomic and functional pipeline used to characterize 19 cultured MB (MB) isolates *in vitro* and *in vivo*. (B) Pairwise average nucleotide identity (ANIm) across the 19 cultured MB isolates. Colour intensity indicates percent nucleotide identity of aligned sequence (83.8–99.9%) and point size indicates alignment coverage, the proportion of each genome pair included in the alignment. Isolates are ordered by species-level cluster. (C) Predicted genomic feature matrix for all 19 isolates grouped by phylogenetic cluster, with feature presence (+) or absence (−) inferred from genome annotation. Features are organized into functional categories associated with microbial ecology and host interaction, including carbohydrate metabolism pathways (polysaccharide utilization loci (PUL), starch degradation, and plant- and host glycan-degrading enzyme families), fermentation products, and secretion systems. (D) Glycoside hydrolase (GH) gene content of 19 MB isolates and two reference genomes, *Bacteroides thetaiotaomicron (B.t.)* and *Akkermansia muciniphila* (*A. m.*). Cell values indicate the number of genes per GH family per genome; colour intensity scales with gene number and saturates at ≥8 genes. GH families are grouped by predicted target substrate (α-glucan, plant glycan, host glycan, peptidoglycan) and ordered by family number within each group. Substrate assignments reflect the dominant characterized activity of each family^2,144^ (CAZy). Isolates are ordered by species-level cluster (C1–C9).

We then set out to investigate the functional potential of our isolates. Genome annotation revealed a pangenome of 3,715 protein families, including a conserved core genome of 537 shared families of genes alongside a large accessory genome, highlighting substantial functional diversity across isolates (**Fig. S1C-E)**. Consistent with previous metagenomic characterization of uncultured MB^2^, our isolates encoded genes associated with central metabolic, stress-response, and host-interaction pathways, including extensive carbohydrate metabolism machinery and fermentation pathways, oxidative stress and secretion systems, and IgA-degrading enzymes (**Fig. 1C, Table S3**).

These genomic features were consistent with a role for MB in nutrient processing and adaptation to the intestinal environment. Notably, all isolates encoded polysaccharide utilization loci (PUL) and enzymes involved in α-glucan utilization, while subsets of isolates additionally encoded distinct repertoires of plant- and host-glycan-degrading enzymes (**Fig. 1C** and **Table S3**). α-Glucans are polysaccharides of α-linked glucose, encompassing dietary starch and resistant starch, maltodextrins, and host- and microbe-derived glycogen. GH families, including the GH13 α-amylase family, target these substrates and hydrolyze α-1,4 and α-1,6 linkages^38^. GH families were grouped according to predicted target substrates (e.g. α-glucan, plant/dietary, host-derived mucin, or cell wall). We then compared the glycoside hydrolase (GH) repertoires of the 19 MB isolates with those of *Bacteroides thetaiotaomicron*, a related Bacteroidales that degrades mucus and *Akkermansia muciniphila* Muc^T^, a specialist mucin degrader^21,39,40^. MB genomes encoded an average of 72±19 GH genes, compared to the 59 encoded by *A. muciniphila* and 275 by *B. thetaiotaomicron*, consistent with the substantially larger genome (6.3 megabases (Mb) of *B. thetaiotaomicron* compared to MB (2.4-3.7 Mb) and *A. muciniphila* (2.7 Mb)). Mucin-associated families comprised only 25% ± 17% of the MB repertoire, compared with 73% in *A. muciniphila* and 46% in *B. thetaiotaomicron*. Twelve of the thirteen host- and mucin-associated GH families present in *A. muciniphila* were represented across the MB collection. The MB isolates we characterize therefore encode a broad carbohydrate-active repertoire, consistent with a potential capacity to engage host glycans alongside diverse dietary and microbial carbohydrate sources (**Fig. 1D**). Furthermore, all isolates encoded genes consistent with pathways for production of acetate, propionate, and succinate as primary fermentation products, while genes for butyrate biosynthesis were absent across the family, suggesting MB are not direct butyrate producers.

All isolates encoded pathways involved in oxidative stress defense, although catalase was present in only a subset of strains, suggesting divergent strategies for adaptation to oxidative environments (**Table S3**). Genes involved in secretion, adhesion, and immune interaction were also variably distributed across isolates (**Fig. 1C, Table S3**). While core secretion system components were universally encoded (e.g., streptopain, type IX secretion system), immune-targeting peptidases such as Peptidase M6 and IgA peptidase M64, as well as specific fimbrial components including the FimA tip adhesin, were restricted to subsets of strains, suggesting isolate-specific capacities to engage mucosal immune defenses and host-associated niches (**Table S3**).

Together, the conserved core metabolic repertoire confirms that our cultured isolates recapitulate the functional predictions derived from uncultured MB metagenomes^2,5^ while accessory variation in carbohydrate metabolism, surface structures, and immune-targeting factors provides a genomic framework for testing how specific bacterial features shape colonization dynamics and host interactions *in vivo*.

### MB can be selectively removed, introduced, and reintroduced in mice

Despite its prevalence in homeothermic animals^2^, MB functional contributions to the intestinal ecosystem and host physiology are poorly understood. We previously demonstrated that osmotic laxative treatment reliably and selectively depletes MB from the mouse gut microbiome^6^. Here, we combined MB depletion with the introduction of our consortium of cultured isolates to investigate the physiological impacts of MB presence or absence in an otherwise intact complex microbiota.

To do this, conventionally raised (CNV) male and female Swiss Webster mice were treated with polyethylene glycol (PEG) to deplete endogenous MB, generating MB-Lost mice (**Fig. 2A, Fig. S2**). MB-Lost mice were separated into two cohorts and transferred into sterile gnotobiotic isolators. One group was left untouched and bred to generate a stable line of “MB-Naive” mice harboring a complex microbiota devoid of MB (**Fig. 2C***, top*). The other cohort was gavaged with a slurry containing 16 of the 19 cultured isolates and subsequently bred to generate “MB-Positive” mice (**Fig. 2C**, *bottom*, **Table S4**). In the resulting progeny, MB was not detected in the feces of MB-Naive cohorts but accounted for ∼30% of the community composition in MB-Positive mice (**Fig. 2D**). As individual isolate discrimination is not possible by V3V4 16S rRNA sequencing due to high sequence similarity across MB isolates, colonization was tracked at the cluster level (Methods). Each cluster achieved a distinct relative abundance: cluster 2 was most abundant (12%), followed by cluster 4 (7%) (**Fig. 2E**). Separately, the same cultured consortium was introduced into 5-week-old MB-Naive mice to generate “MB-Introduced” animals (**Fig. 2F**), enabling direct comparison between an MB-deficient microbiota, MB colonization throughout development, or via exposure later in life. Importantly, despite the presence of an established complex microbiota, isolates from the MB consortium readily colonized adult MB-Naive mice (>20% abundance 21 days post-introduction), demonstrating a strong capacity for ecological establishment and persistence within the intestinal community (**Fig. 2G, H**). All clusters but one remained detectable over the three-week observation period, although their relative abundances varied. Six clusters (1, 2, 3, 4, 7, and 8) established at greater than 2% relative abundance, while others persisted at lower abundance (cluster 6) or failed to establish (cluster 5), indicating species or strain-specific differences in ecological fitness within a complex intestinal community (**Fig. 2I**).

**Figure 2.**
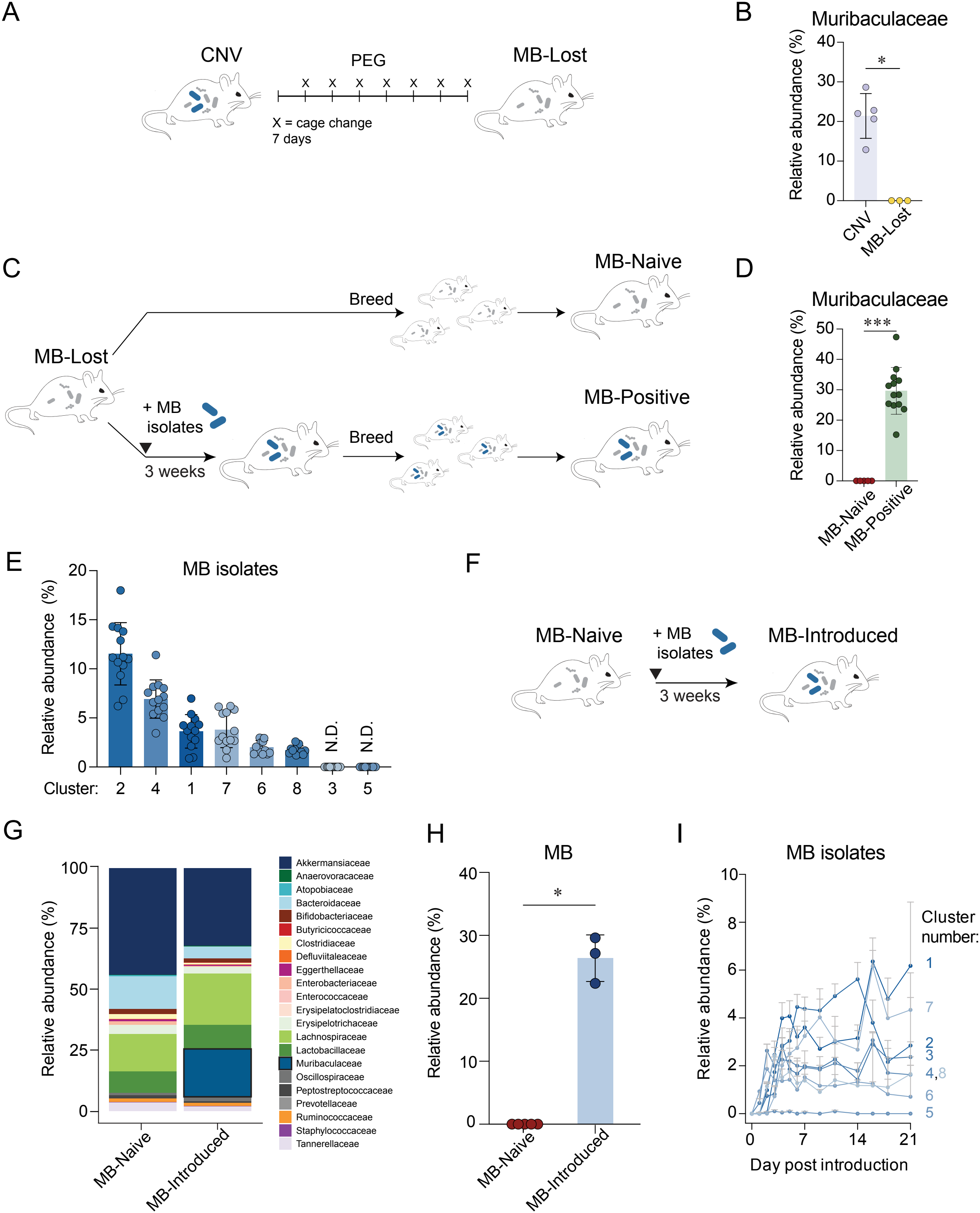
Cultured MB isolates stably establish in complex intestinal microbial communities. (A) CNV mice were treated with PEG in drinking water for 7 days with daily cage changes to preferentially deplete endogenous MB (MB-Lost). (B) MB relative abundance in the fecal microbiome of CNV and MB-Lost mice. (C) Generation of MB-Naive and MB-Positive animals. One cohort of MB-Lost mice was left untouched and bred to generate a stable line of MB-Naive mice. The other cohort of MB-Lost mice was gavaged with a consortium of 16 of the 19 cultured MB isolates and subsequently bred to generate MB-Positive mice. (D) MB relative abundance in faeces from MB-Naive and MB-Positive mice. (E) Relative abundance of MB isolates, resolved to the cluster level via 16S rRNA sequencing, in the MB-Positive fecal microbiome. (F) MB-Naive mice were gavaged with 16 cultured MB isolates to generate MB-Introduced mice. (G) Family-level bacterial relative abundance in MB-Naive and MB-Introduced mice. (H) Family-level MB relative abundance in the fecal microbiome of MB-Naive and MB-Introduced mice (day 21 post-gavage). (I) Longitudinal relative abundance of MB clusters in MB-Introduced mice over 21 days. N.D., not detected. *, p < 0.05; **, p < 0.01; ***, p < 0.001. Statistical comparisons were performed using Kruskal–Wallis tests with Dunn’s multiple-comparisons correction. Error bars indicate ± SD.

Given the diversity of GH content across MB genomes (**Fig. 1D**), we asked whether carbohydrate utilization capacity was associated with colonization. In MB-Positive mice that acquire MB as part of their endogenous microbiota, host- and mucin-associated GH content was not significantly associated with abundance across the eight clusters (Spearman *ρ* = −0.46, p = 0.26, n = 8 clusters): the two strongest colonizers, clusters 2 and 4, encoded the smallest mucin-targeting repertoires (2 host/mucin GH genes each, under 5% of total GH), while the most mucin-enriched clusters, 1 and 6, were intermediate colonizers. Abundance instead correlated with capacity for α-glucan hydrolysis (Spearman *ρ* = 0.85, p = 0.007). The α-glucan hydrolase families of Clusters 2 and 4 were particularly enriched in GH13 genes and comprised 41% and 48% of the entire GH repertoire compared to 17-20% in all other clusters (**Fig. 1D**). In contrast, the two clusters that failed to establish (3 and 5) in the MB-Positive microbiome encode the largest and broadest plant-glycan repertoires (**Fig. 1D)**. Applying the same analysis to a cohort of MB-Introduced mice who were exposed to the MB consortium in adulthood revealed no association with either α-glucan (*ρ* = 0.26, p = 0.53) or host- and mucin-associated GH content (*ρ* = −0.14, p = 0.74), indicating that carbohydrate metabolic pathways required for MB niche establishment may differ in these conditions.

Collectively, these data demonstrate that most MB isolates from our cultured consortium can establish within a complex microbiota in the absence of external interventions to overcome colonization resistance (e.g. antibiotics). More broadly, these data establish a framework for determining MB contributions to physiological function *in vivo*.

### MB colonization is associated with increased SCFA biosynthesis and diversity of butyrate-producing bacteria

Genomic predictions suggest that a core metabolic function of MB is carbohydrate utilization and production of acetate and propionate (**Fig. 1C**). Indeed, enzymes responsible for metabolizing acetyl-CoA to acetate (phosphotransacetylase (Pta), acetate kinase (AckA), and succinyl-CoA to propionate via the methylmalonyl-CoA pathway (methylmalonyl-CoA mutase (MutAB), methylmalonyl-CoA epimerase))^41,42^ are encoded in all of the MB consortium strains (**Table S5**). Thus, we hypothesized that SCFA metabolism would be altered in the absence of MB. To test this, we measured short and branched-chained fatty acid abundance in the cecal contents of MB-Positive, MB-Naive, and MB-Introduced mice. No differences were observed in the concentration of valeric, isobutyric, or isovaleric fatty acids (**Fig. S3A**); however, acetate and propionate were significantly reduced in MB-Naive mice (by 25% and 18%, respectively, p < 0.05), compared to MB-Positive mice (**Fig. 3A**). Cecal acetate and propionate levels were not significantly different in MB-Introduced mice compared to either MB-Positive or MB-Naive cohorts (**Fig. 3A**), suggesting partial restoration of the metabolic pathways that generate these SCFAs.

**Figure 3.**
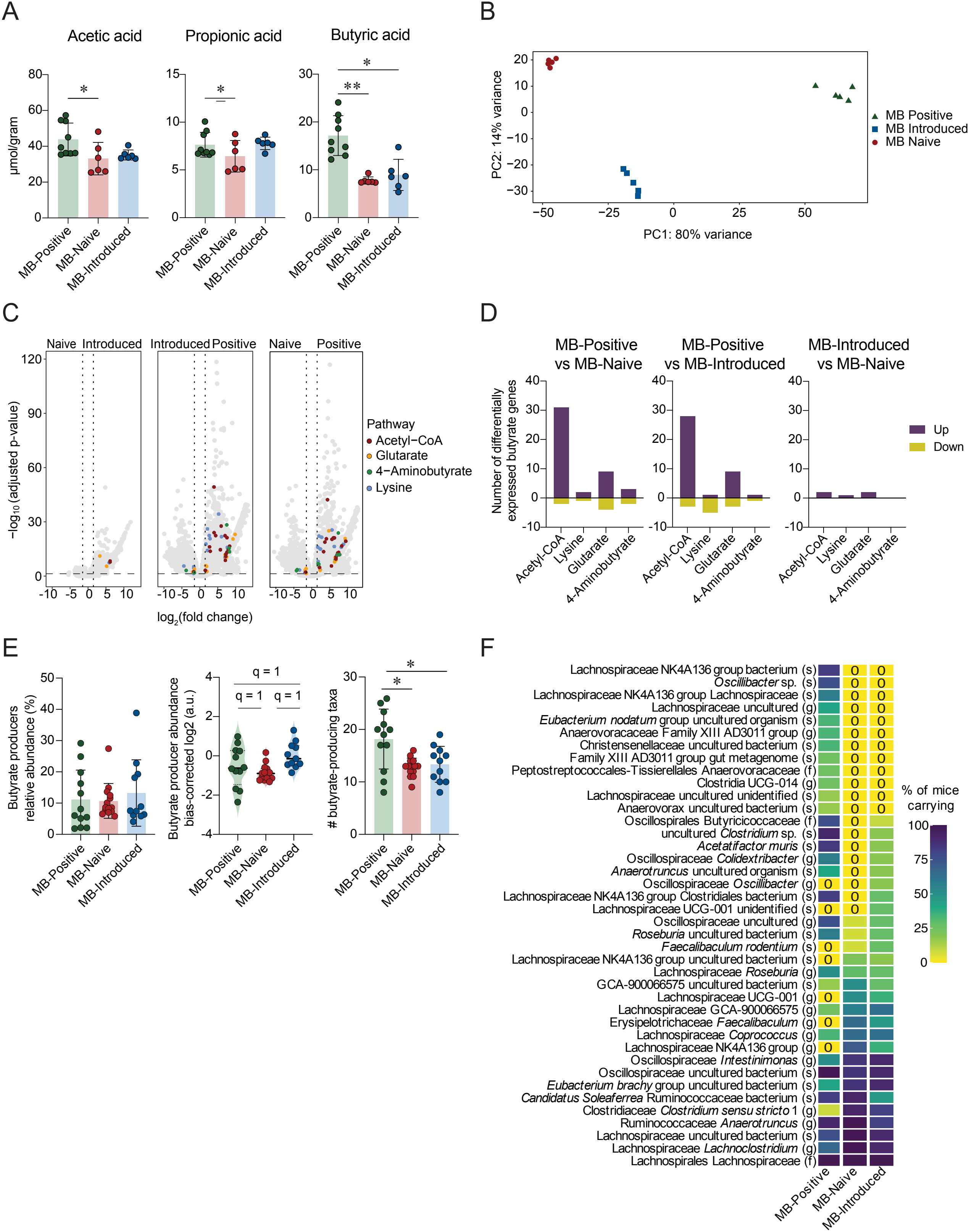
MB colonization is associated with higher cecal butyrate and a more diverse community of butyrate-producing bacteria. (A) Cecal acetic acid, propionic acid, and butyric acid concentrations measured by GC-MS in MB-Positive, MB-Naive, and MB-Introduced mice. (B) Principal component analysis of metatranscriptomic profiles from cecal RNA extracted from MB-Positive, MB-Naive, and MB-Introduced mice. (C) Volcano plots of differentially abundant transcripts for MB-Introduced vs. MB-Naive, MB-Positive vs. MB-Introduced, and MB-Positive vs. MB-Naive mice. Grey points indicate all genes; coloured points indicate genes assigned to butyrate biosynthesis pathways (acetyl-CoA, glutarate, 4-aminobutyrate or lysine). Dashed lines indicate the significance thresholds (adjusted p < 0.05, |log_2_FC| > 1.5). (D) Number of butyrate biosynthesis genes with significantly higher (up) or lower (down) transcript abundance in each comparison, grouped by pathway (acetyl-CoA, n = 72; lysine, n = 15; glutarate, n = 34; 4-aminobutyrate, n = 18). Genes were counted as differentially abundant at an adjusted p-value < 0.05 and |log_2_FC| > 1.5; no statistical test was applied to the counts themselves. (E) Combined relative abundance of acetyl-CoA butyrate-producing bacteria (*left*), their bias-corrected abundance (*centre*), and the number of distinct butyrate-producing taxa carried by each mouse (*right*), determined by 16S rRNA gene sequencing of fecal DNA. (F) Percentage of mice in each group carrying each of the 40 acetyl-CoA butyrate-producing lineages detected, ordered by prevalence in MB-Positive mice. A value of 0 indicates a lineage that was undetected in every mouse of that group. Taxonomy follows SILVA nomenclature, with the assigned rank indicated as (f) family, (g) genus or (s) species. Statistical comparisons in (A) were performed using one-way ANOVA on log-transformed concentrations followed by Tukey’s multiple-comparisons test, n = 9, 6 and 6 mice. (B-D), n = 5 per group. (E, *centre*), global and pairwise q-values were obtained from ANCOM-BC2. (E, *right*), group differences were assessed by Kruskal-Wallis test, followed by pairwise two-sided Wilcoxon rank-sum (Mann-Whitney) tests with Benjamini-Hochberg correction across the three comparisons. (E, F) MB-Positive, n=12; MB-Naive, n=14; MB-Introduced, n=11 samples. Symbols are defined as p < 0.1; *, p < 0.05; **, p < 0.01; ***, p < 0.001; ****, p < 0.0001. Error bars indicate ± SD.

The concentration of cecal butyrate was also significantly reduced in MB-Naive and MB-Introduced mice (by 55%, p < 0.01 and 48%, p < 0.05 respectively) compared to MB-Positive mice (**Fig. 3A**, *right*). Because butyrate biosynthesis genes were uniformly absent from the genomes of all isolates in the MB consortium (**Fig. 1C**), these findings suggested a potential role for MB to indirectly support butyrate production through ecological interactions with other members of the microbial community. To assess this hypothesis, we performed metatranscriptomic sequencing of the cecal contents, which revealed distinct microbial transcriptional states across all three groups (**Fig. 3B, Fig. S3B**). We identified 139 genes associated with butyrate biosynthesis through the acetyl-CoA, glutarate, 4-aminobutyrate and lysine pathways^41^ that differed between groups (p adj < 0.05 and |log_2_FC| > 1.5; **Fig. 3C, Table S6**). Notably, 2-by-2 comparisons of MB-Positive vs. MB-Naive or MB-Introduced microbiomes indicated similar patterns of differential gene expression (45 or 39 up, 9 or 12 down, respectively) with an enrichment in butyrate biosynthesis genes of the acetyl-CoA pathway in MB-positive mice (**Fig. 3D***, left & middle*). In contrast, only 5 butyrate biosynthesis genes were enriched in MB-Introduced vs. MB-Naive mice (**Fig. 3D***, right*). These data align with cecal butyrate measurements and the lack of butyrate synthesis genes in MB genomes.

To further examine the enrichment of genes relevant to the acetyl-CoA pathway of butyrate biosynthesis that were elevated in MB-Positive mice, we identified putative butyrate-producing taxa in the 16S rRNA data by phylogenetic placement with PICRUSt2 hidden-state prediction^43^ against a reference set of 1,556 gut genomes screened for the complete acetyl-CoA butyrate synthesis pathway^44^ (Methods). Consistent with the isolate genomes, all 94 MB ASVs were independently assigned as pathway-negative. The combined relative abundance of acetyl-CoA butyrate-producing bacteria did not differ between groups (11.2%, 10.7% and 13.2%; p = 0.67), nor did their bias-corrected abundance (ANCOM-BC2^45^, global q = 0.37, all pairwise q = 1.0; **Fig. 3E**). MB-Positive mice, however, carried more distinct butyrate-producing lineages than either group born with a microbiome lacking MB (18.2 vs. 12.8 in MB-Naive, 13.4 in MB-Introduced; p < 0.05 for both comparisons; **Fig. 3E**). PICRUSt2 identified 40 acetyl-CoA carrier lineages across the 3 MB cohorts, 33 of which were present at detectable levels in MB-Positive mice (**Fig. 3F**). In contrast, only 20 acetyl-CoA competent taxa were detected in MB-Naive mice. Following MB-Introduction, 12 taxa remained undetectable, but 8 ‘re-emerged’ in at least one mouse of the cohort, suggesting that the presence of MB may have supported their recovery, albeit with reduced relative abundance compared to MB-Positive (**Fig. 3F**). Acetyl-CoA competent lineages uniquely detected in MB-Positive mice included members of the Anaerovoracaceae family, Lachnospiraceae, Oscillospiraceae, Christensenellaceae and Clostridia_UCG-014.

Together, these findings demonstrate that cecal butyrate concentrations and the abundance of butyrate biosynthesis transcripts were higher in microbiotas containing MB and a more diverse community of predicted butyrate-producing bacteria. Further, specific taxa lost following MB depletion were not fully recovered by subsequent MB introduction, limiting recovery of microbiome-based butyrate biosynthesis, suggesting that MB contributes to the maintenance of diverse butyrate-producing taxa, and that in the absence of MB, this ecological support function is not fully compensated for by other microbiota members. Consistent with this, introduction of MB in adulthood was insufficient to recover the broader transcriptional and ecological features associated with long-term MB colonization.

### MB presence is associated with maintenance of colonic mucus layer thickness and organization

MB colonization is correlated with changes to the intestinal environment that are predicted to affect the mucus layer^47^. Lifelong MB colonization correlated with increased luminal butyrate and representation of butyrate-producing bacteria (**Fig. 3A, E, F**). Butyrate is a primary energy source for colonocytes that can support mucin expression and synthesis in epithelial cell cultures and colonic biopsies^48–50^. We therefore examined how MB presence affects colonic mucus layer thickness and organization.

We stained and imaged proximal colon tissue sections via confocal microscopy in CNV, MB-Positive, MB-Naive, and MB-Introduced mice. In contrast to the thick, highly organized mucus layer of CNV and MB-Positive mice, the colonic mucus layer of MB-Naive mice was thinner and structurally disorganized (**Fig. 4A**, mucus quantification method in **Fig. S4A**). Quantification confirmed that both mucus thickness and epithelial mucus coverage were significantly reduced in MB-Naive compared to MB-Positive mice (**Fig. 4B,C**, p < 0.05, p < 0.01, respectively). Introduction of the MB isolate consortium was sufficient to increase mucus thickness and coverage to levels comparable to MB-Positive mice, demonstrating that colonic mucus homeostasis is responsive to MB colonization in adulthood (**Fig. 4A-C**). Notably, mucosal thickness and organization were not associated with elevated goblet cell numbers in MB-colonized animals (**Fig. 4D**).

**Figure 4.**
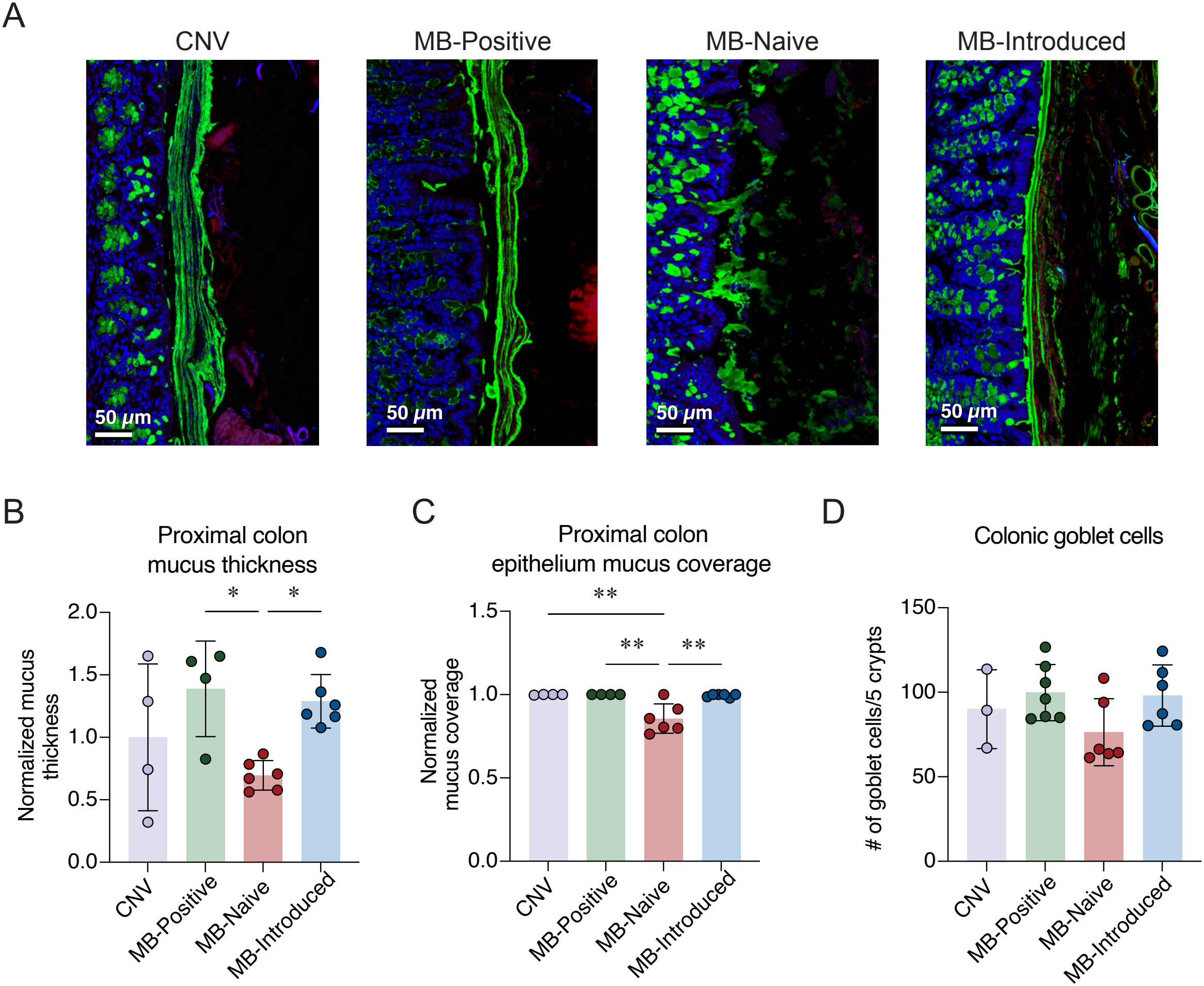
MB presence is associated with maintenance of colonic mucus thickness and organization. (A) Representative fluorescence in situ hybridization (FISH) and confocal microscopy images of proximal colon tissue from CNV, MB-Positive, MB-Naive, and MB-Introduced mice. Bacteria were stained with the EUB338 all-bacteria FISH probe (red), host epithelium with DAPI (blue), and the mucus layer with lectin UEA I (green). Scale bars = 50 µm. (B) Quantification of proximal colon mucus thickness and (C) epithelial mucus coverage from individual mice per treatment group, each normalized to the CNV group mean. The measurement approach is shown in Fig. S4A. (D) Average goblet cell count per 5 crypts. Representative Alcian blue images are shown in Fig. S4B. Statistical comparisons in (B,C) were assessed via one-way ANOVA, CNV, n=4; MB-Positive, n=4; MB-Naive, n=6; MB-Introduced, n=6. Statistical comparisons in (D) were made using the Kruskal-Wallis and Dunn’s multiple comparisons tests, CNV, n=3; MB-Positive, n=7; MB-Naïve, n=6; MB-Introduced, n=6. *, p < 0.05; **, p < 0.01. Error bars indicate ± SD.

Collectively, these data suggest that MB presence supports maintenance of a thick, organized colonic mucus layer that occurs independently of cecal butyrate concentrations or goblet cell numbers. Because MB presence also alters community composition and metabolic output (**Figs. 2, 3**), these experiments cannot distinguish direct effects of MB on the mucosa from effects mediated by accompanying changes in the wider community.

### Host-intrinsic mucosal regulation pathways are minimally affected by MB

MB colonization has been detected throughout the proximal and distal gastrointestinal tract^51^. To investigate the effects of MB presence on transcriptional regulation of host intestinal tissue, including those associated with mucus production, we performed RNA sequencing on bulk tissue from the distal ileum and proximal colon of MB-Naive, MB-Positive, MB-Introduced (days 3 and 21 post-gavage) mice to capture host responses associated with short and long-term MB colonization. Relative to MB-Naive mice, ileum and colon tissues from MB-Introduced and MB-Positive mice exhibited between 15-75 differentially expressed genes (DEGs) (|log_2_FC| > 1, adjusted p-value < 0.05) (**Fig. 5A-C, S5A-B**). Given our observation that colonic mucus thickness is associated with MB colonization, we analyzed expression profiles of genes related to goblet cell differentiation and mucus production. Consistent with the observation that goblet cell numbers per crypt were unaffected by MB presence, genes associated with goblet cell differentiation (*Atoh1/Math1, Gfi1, Klf4, Spdef*^52^) were not among the significant DEGs detected in either the colon or ileum following MB colonization. We then examined genes associated with mucus production. Despite the restoration of mucus thickness, intestinal *Muc2, Tff3*, and *Retnlb* expression were not significantly affected by MB colonization status (**Fig. 5D-F**), suggesting that MB-dependent restoration of the mucus layer occurs independently of transcriptional changes in these canonical mucus-associated genes^53–55^.

**Figure 5.**
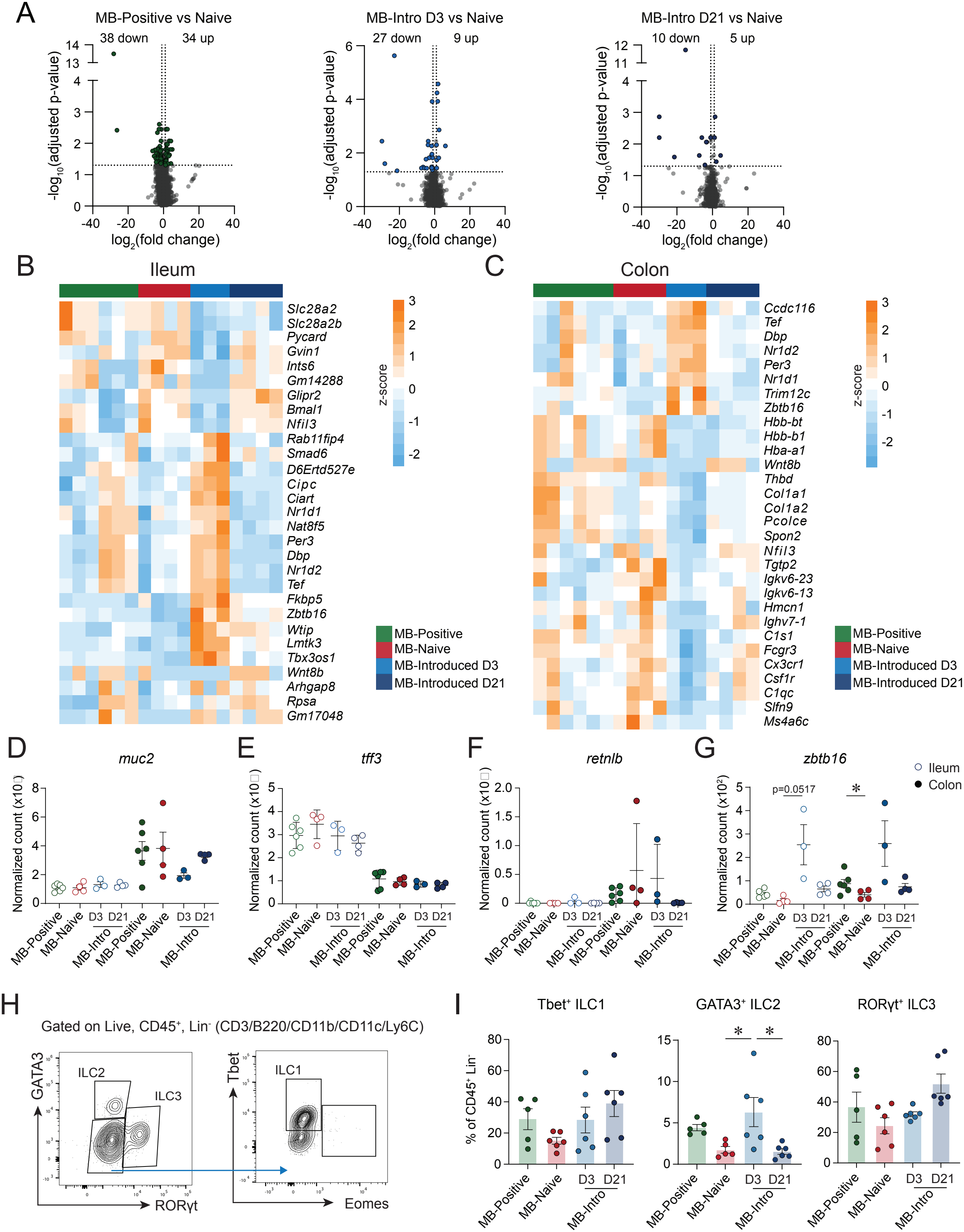
MB colonization induces limited intestinal transcriptional responses and transient expansion of GATA3^+^ ILC2s. (A) Volcano plots of differential gene expression in colonic tissues isolated from MB-Positive, MB-Naïve, MB-Introduced mice at day 3 and 21 (|log_2_FC| > 1, adjusted p-value < 0.05). The number of genes up- and down-regulated in each group relative to MB-Naive is labelled in each quadrant. (B, C) Hierarchical clustering of all differentially expressed genes in ileal (B) and colonic (C) tissue from MB-Introduced and MB-Positive vs. Naive mice. (D-G) DESeq2 normalized expression levels of *Muc2*, *Tff3*, *Retnlb* and *Zbtb16*, in ileal (open circle) and colonic (closed circle) tissue. (H) Representative gating strategy to detect ILC populations as a percentage of live, CD45^+^ singlets, Lineage (Lin)^-^ (CD3^-^, B220^-^, CD11c^-^, CD11b^-^, Ly6C^lo^) cells in the small intestine lamina propria (SILP). (I) Frequency of Tbet^+^ ILC1s, GATA3^+^ ILC2s, and RORγt^+^ ILC3s. Statistics by Mann-Whitney test (D-G) or one-way ANOVA with Tukey’s multiple comparisons test (I). Error bars represent mean ± SEM. Data are shown from one (A-G) or two pooled (H-I) independent experiments, n=3-6 mice per group.

The modest effect of MB on the intestinal transcriptional landscape suggested that unlike other commensal taxa (e.g. *Akkermansia,* Clostridia cluster XIVa, or SFB) that modify intestinal epithelial and immune cell transcriptomes^29,56–58^, MB might not trigger epithelial stress responses or immune activation when introduced into a complex microbiome niche. Despite the limited transcriptional response, one gene of interest, *Zbtb16*, was transiently up-regulated in both the ileum and colon at day 3 post-MB introduction (**Fig. 5B-C, G**). *Zbtb16* encodes PLZF, a transcription factor highly expressed in innate-like T cell lineages and innate lymphoid cell precursors (ILCp), including a rare intestinal ILCp population that can give rise to mature ILC1, ILC2 and ILC3 cells that play complementary and coordinated roles in protecting intestinal mucosal barrier surfaces^59^. Thus, we used flow cytometry to assess whether the transient increase in *Zbtb16* expression was associated with changes in ILC populations in the small intestinal lamina propria (SILP) (**Fig. 5H**). The frequency of GATA3^+^ ILC2s, but not Tbet^+^ ILC1 or RORγt^+^ ILC3, followed similar kinetics to *Zbtb16* expression, reaching a significant enrichment at day 3 post-MB introduction (1.58 to 6.03% of CD45^+^Lin^-^; p < 0.05), and returning to levels comparable to MB-Naive controls by day 21 (**Fig. 5I**). These data are consistent with recent reports of MB-induced ILC2 population expansion in the stomach and support the possibility that MB similarly promotes transient ILC2 responses in the intestine^31^. Importantly, ILC2s promote goblet cell differentiation, mucus production, and epithelial turnover^60,61^. Whether the transient expansion of MB-elicited ILC2s contributes to mucosal barrier integrity in the absence of transcriptional regulation of mucus producing genes requires further investigation.

### CD4^+^ T cell response in gut associated lymphoid tissues are minimally affected by MB introduction

Seminal studies demonstrating the robust effects of isolated commensal microbial species on intestinal and systemic CD4^+^ T helper cell differentiation^28–30,62–64^ prompted our assessment of whether MB presence or colonization influenced CD4^+^ T cell subsets. Consistent with the limited effect of MB presence or colonization on the overall intestinal transcriptional landscape, we detected no differences in the frequency of CD4^+^ T cells (**Fig. S5C**), expression of the Th1-identifying transcription factor Tbet, or RORγt^+^ Th17 and Foxp3^+^ Treg subsets in the intestinal draining mesenteric lymph nodes (mLN) through day 21 post-inoculation (**Fig. 6A-C, S5C**). In contrast, MB introduction elicited a modest but significant increase in the frequency of CD4^+^ T follicular helper (Tfh) cells in the mLN (**Fig. 6D**). Together, these data indicate that MB can be detected by the immune system without triggering robust Th1, Th17, or Treg responses that have been associated with other immunostimulatory commensals.

**Figure 6.**
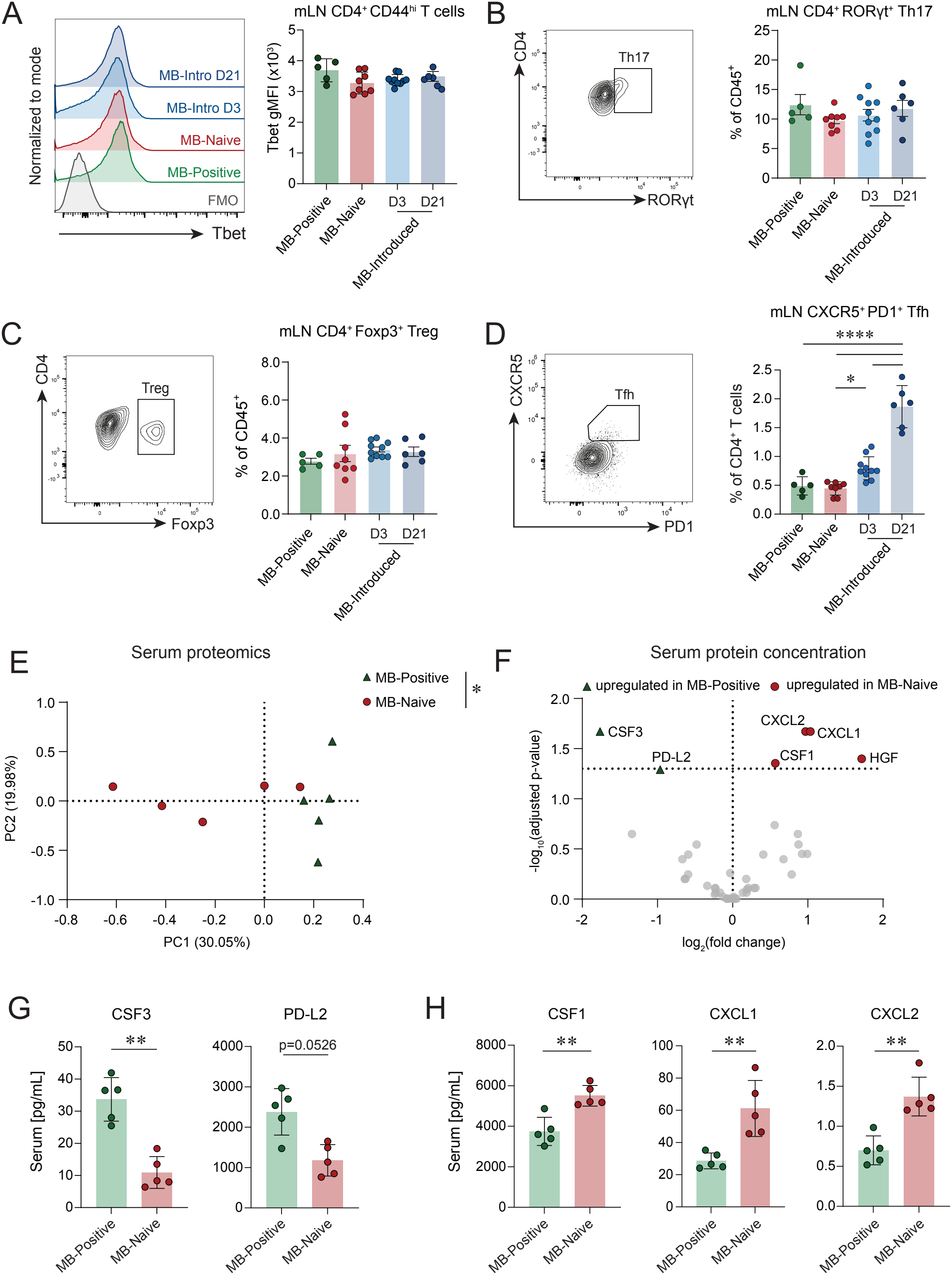
Immune recognition of MB is associated with limited inflammatory responses. (A-D) CD4^+^ T helper cell subsets in mesenteric lymph nodes (mLN). Geometric mean of Tbet^+^ Th1 cells (A), representative flow plots (*left*) and quantified frequencies (*right*) of RORγt^+^ Th17 (B), Foxp3^+^ Tregs (C), and CXCR5^+^ PD1^+^ Tfh cells (D). (E-H) Olink proteomic analysis of serum analytes from MB-Naive or MB-Positive mice. (E) Principal component analysis (p < 0.05) and (F) differential cytokine expression (adjusted p-value < 0.05). (G-H) Serum concentrations of select proteins. Statistics by one-way ANOVA with Tukey’s multiple comparisons test (A-D), PERMANOVA with multiple pairwise comparisons (E), or Mann-Whitney with Holm-Šídák multiple corrections test (G-H). Significance threshold: p = 0.05, |log_2_FC| = 0.5. Error bars represent mean ± SEM. Data in (A-D) is pooled from two independent experiments with n=5-10 mice per group; data in (E-H) represents one independent trial with n=5 mice per group.

To determine whether local immune and transcriptional changes associated with MB colonization were accompanied by systemic immune responses, we performed serum proteomics on MB-Naive and MB-Positive mice. Broad serum cytokine profiling revealed significant differences in the overall cytokine expression between MB-Naive and MB-Positive mice (p < 0.05) (**Fig. 6E, S5D**), a distinction that appeared to be driven by a few individual cytokines (adjusted p value <0.05) (**Fig. 6F**). Colony-stimulating factor 3 (CSF3), a cytokine that stimulates neutrophil production during inflammation and innate immune responses to bacteria^65^, was modestly but significantly elevated in MB-Positive mice, suggesting some innate immune adaptation in the presence of an MB-containing microbiota (**Fig. 6G**). We also observed a trend toward increased levels of soluble Programmed cell death 1 ligand 2 (PDCD1LG2, PD-L2) in MB-Positive mice (**Fig. 6G**). PD-L2 is an immune checkpoint ligand that negatively regulates T cell activation^66^, and increased availability of this inhibitory protein is consistent with the minimal CD4^+^ T cell response following MB introduction. In comparison, serum concentrations of colony-stimulating factor 1 (CSF1) and the closely related neutrophil chemoattractants CXCL1 and CXCL2 were elevated in MB-Naive mice (**Fig. 6H**). CSF1 is the primary growth factor responsible for macrophage differentiation and proliferation^67^, and the modest increase in circulating protein levels was accompanied by increased gene expression of its receptor, *Csf1r*, in the colon of MB-Naive mice (**Fig. 5C**). Notably, the magnitude of differences in serum CSF1, CSF3, CXCL1 and CXCL2 are well below the ranges typically detected in bacterial infection models^68–71^. Further, levels of circulating pro-inflammatory cytokines, including IFNγ, TNF and IL-17A (**Table S7**), were not affected by MB colonization status. These data provide additional support for a model where despite immune recognition, MB presence is associated with limited effects on immune homeostasis, which may facilitate stable colonization.

### MB Introduction leads to IgA recognition in the gut

Finally, we tested B cell responses as an indicator of whether MB colonization may be aided by immune evasion or tolerance. The germinal center (GC) B cell reaction is essential for generating high-affinity, class-switched antibody responses to novel antigens, including commensal microbes^63,72^. We reasoned that if MB employed immune evasion strategies to achieve robust colonization in an established microbiota, GC B cell responses may not be elicited. However, at day 21 post-MB introduction, a time point at or past the typical peak of adaptive immune responses to other commensals^73,74^, we detected a modest but significant expansion of CD19^+^ GL7^+^ CD95^+^ GC B cells in the mLN (MB-Naive: 1.46% vs. MB-Introduced, d21: 3.77% of CD45^+^; p < 0.0001) (**Fig. 7A**), indicating that MB may be directly recognized by the host humoral immune system. A further hallmark of B cell recognition is activation of antigen-specific B cells and production of circulating IgA and IgG that can restrict commensals to their physiological niche^26^. Consistent with this, MB-specific IgA and IgG were detected in the serum of MB-Introduced mice at day 21 post-colonization, while no signal was detected in MB-Naive controls (**Fig. 7B, S6A**).

**Figure 7.**
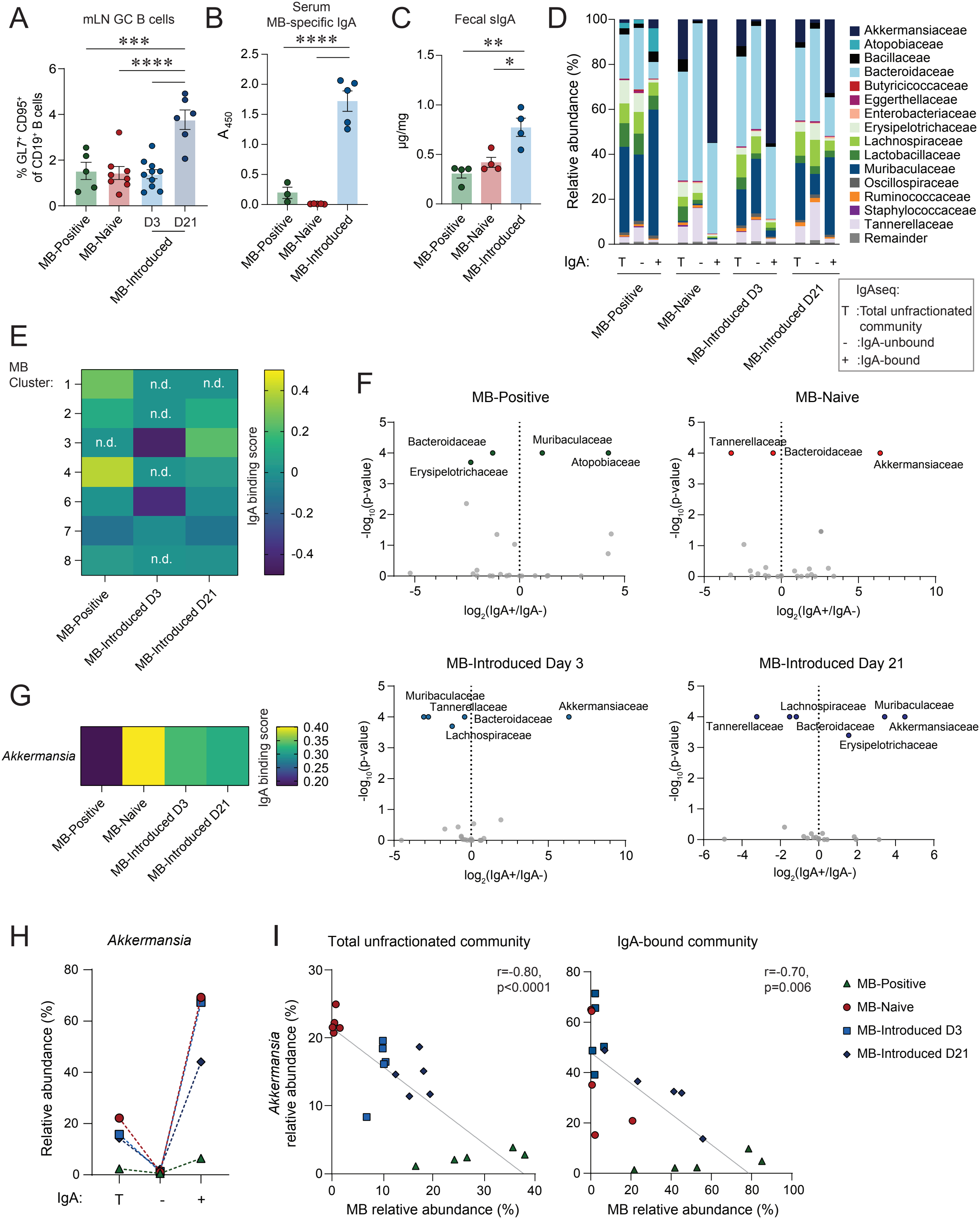
MB alters secretory IgA in the gut and serum. (A) Quantified frequency of GL7^+^ CD95^+^ GC B cells from the mLN. (B) MB-specific IgA levels in serum from MB-Positive, MB-Naive and day 21 MB-Introduced mice as measured by ELISA. (C) Total SIgA levels (μg/mg) in fecal contents from MB-Positive, MB-Naive, and day 18-21 MB-Introduced mice measured by ELISA. (D-I) IgA-SEQ was performed on bacteria isolated from fecal samples and sorted into IgA-bound (IgA+) and IgA-unbound (IgA-) fractions. Enrichment across different fractions was defined as the relative abundance within the unsorted (total) fraction, compared to the relative abundance within a sorted (IgA-bound or IgA-unbound) fraction for a given bacterial family. IgA binding scores are calculated probabilities of the strength of IgA binding against individual bacterial families or isolates. (D) Family-level abundance of 16S rRNA sequences pooled within experimental groups and IgA fraction. (T) = total unsorted fraction, (-) = IgA unbound fraction, (+) = IgA bound fraction. (E) Probability based IgA binding scores for individual MB clusters in MB-Positive, MB-Introduced day 3, and MB-Introduced day 21. (F) Volcano plot showing differential enrichment of bacterial families in IgA-bound versus IgA-unbound fractions in MB-Positive, MB-Naive, MB-Introduced day 3, and MB-Introduced day 21 mice. Grey dots indicate all non-statistically significant bacterial families. Colored dots indicate bacterial families with significantly higher or lower probability of IgA binding within all experimental groups (p < 0.05, q < 0.05, |log_2_FC| > 1). (G) Probability based IgA binding scores for *Akkermansia* in MB-Positive, MB-Naive, MB-Introduced day 3, and MB-Introduced day 21 mice. (H) Pooled *Akkermansia* relative abundance compared within each IgA fraction (Total [T], IgA-, IgA+). (I) Correlation between MB and *Akkermansia* relative abundances in the total unfractionated community (left) and IgA-bound fraction (right) after introduction of MB or presence of MB. Data is shown as mean ± SEM (A-C). Statistics by one-way ANOVA with Tukey’s multiple comparisons test (A-C), Spearman’s rank correlation (I). Error bars represent mean ± SEM. n = 5-10 (A) or 3-5 (B-I) mice/group. Data is pooled across two (A) or from one independent experiment (B-H).

Interactions between secretory IgA (sIgA) and commensal or pathogenic bacteria in the intestinal lumen can have diverse impacts, either protecting host tissues from infection by coating pathogens (immune exclusion)^75–77^ or being exploited to facilitate stable colonization (immune inclusion)^78–80^. The presence of IgA proteolytic enzymes in select pathogenic and commensal bacterial species has led to speculation that microbe-directed IgA degradation may be a mechanism of immune evasion^81,82^. The recent characterization of *Tomasiella immunophila (T. immunophila)*, a MB family member with robust IgA-degrading capacity isolated from the murine microbiota^10^, led us to investigate the impact of the MB consortium on sIgA levels in a complex community. Given our finding that numerous MB clusters encode genes for putative IgA peptidases capable of selective IgA degradation (e.g., IgA peptidase M64 metallopeptidase was present in 5/9 clusters, **Fig 1C**), we hypothesized that despite the increase in circulating MB-specific IgA (**Fig. 7B**), MB colonization or introduction may be associated with decreased concentrations of fecal sIgA. Contrary to our hypothesis, fecal sIgA levels were similar between MB-Positive and Naive mice and were elevated following MB introduction, a finding that aligns with the observed GC B cell expansion (**Fig. 7A,C**). These findings indicate that despite the presence of genomically encoded putative IgA peptidases, the MB consortium does not lead to fecal sIgA degradation under the conditions examined.

We then performed IgA-SEQ^83^ on IgA-bound and IgA-unbound fecal contents to evaluate whether individual MB clusters within the consortium dominate the MB-specific IgA response of the intestinal lumen, and whether this correlates with the presence of IgA peptidase genes in specific clusters (**Fig. S6B**). MB isolates belonging to clusters 1, 2, 3, 4, 6, 7 and 8 were detected in the fecal pellets of MB-Positive and/or MB-Introduced cohorts (but not 5 or 9, consistent with independent cohorts) (**Fig. S6C-D**). Compared to the overall relative abundance of MB in the fecal microbiome of MB-Positive mice (<40%), MB was overrepresented in the IgA-bound community (56% relative abundance) (**Fig. 7D, S6C**). Consistent with established timelines for de novo generation of antigen-specific IgA responses and the emergence of MB-directed IgG and IgA 18-21 days post-introduction (**Fig. 7B, S6A**)^73,74^, MB family members made up <5% of the IgA-bound fraction at day 3 post-introduction but >40% by day 21 (**Fig. 7D**).

Next, we assessed whether MB cluster-specific fecal sIgA binding correlated with colonization abundance. Within the IgA-bound fraction of MB-Positive mice, isolates in clusters 2 and 4 dominated the population (**Fig. S6D, E**). Post MB-Introduction, the dominant MB clusters in MB-Introduced fecal pellets were Clusters 2 and 3 (**Fig. S6D, E**). To estimate the likelihood of a given MB cluster being bound by IgA, MB cluster relative abundance as a percentage of the total MB pool in the unfractionated, IgA-unbound, and IgA-bound fractions were used to generate probability-based IgA binding scores (-1 to 1, positive values represent a higher likelihood of binding)^84^. In MB-Positive mice, clusters 4, 1, and 2 demonstrated the highest IgA binding scores (0.40, 0.27, and 0.11, respectively) (**Fig. 7E**), while clusters 2, 3 and 4 scored highest at day 21 post-MB introduction (0.11, 0.22, and 0.03, respectively) (**Fig. 7E**). Differences in colonization success of some MB clusters between MB-Positive and MB-Introduced cohorts (e.g. cluster 1 was detected in MB-Positive but not MB-Introduced, cluster 3 was detected in MB-Introduced but not MB-Positive samples, although both were enriched in the IgA-bound fraction) precluded comparative analysis across experimental groups. Despite this, some patterns in IgA binding scores and colonization efficiency emerged.

First, relative abundance and IgA binding scores of cluster 2 were similar between MB-Positive and MB-Introduced mice on day 21, suggesting that isolate(s) in this cluster can colonize the intestinal tract despite immune recognition (**Fig. 7E**, **Fig. S6D**). Second, the correlation between high relative abundance of cluster 4 with strong IgA binding in MB-Positive mice could suggest a role for IgA-mediated colonization. However, the single MB isolate found in cluster 4 achieved a similar relative abundance in the unfractionated microbiome of MB-Introduced mice without a corresponding enrichment in the IgA-bound fraction at day 21, indicating that robust colonization of this MB isolate can occur independent of IgA-mediated immune inclusion (**Fig. 7E**, **S6D**). Finally, we investigated a potential correlation between IgA binding score and genomic encoding of IgA peptidase, which has been proposed to enhance colonization via immune evasion^10^. Interestingly, despite the presence of IgA peptidase genes in clusters 3, 6, and 7 (**Fig. 1C**), only cluster 7 had a negative IgA-binding score (-0.12 and -0.11 in MB-Positive and MB-Introduced day 21, respectively) suggesting that IgA peptidase genes do not directly correspond to a reduced likelihood of IgA immune evasion (**Fig. 7E**).

We then asked whether the presence of MB alters IgA binding patterns of the surrounding microbial ecosystem. Specifically, we evaluated which bacterial families were most and least likely to be IgA-bound in each experimental group. Across all groups, Bacteroidaceae had a low likelihood of IgA binding, along with Lachnospiraceae and Tannerellaceae in MB-Naive and MB-Introduced groups (**Fig. 7F**). Consistent with previous reports^63^, certain members of the microbiota were more likely to be bound by IgA, including MB and *Akkermansia* (**Fig. 7F**). Notably, we observed that the high relative abundance of *Akkermansia* in the unfractionated and IgA-bound microbial communities of MB-Naive cohorts appeared to diminish in mice with stable MB communities (MB-Introduced day 21 and MB-Positive) (**Fig. 7G-H**), prompting us to assess whether MB colonization could be directly correlated with a reduction in the relative abundance of a distinct IgA-bound bacterial family in a complex microbiome. In both the total and IgA-bound fractions, there was a significant inverse correlation between the relative abundances of MB and *Akkermansia* (r = -0.80, p < 0.0001 in the total community; r = -0.70, p = 0.006 in the IgA-bound) (**Fig. 7I**) that was not replicated in the IgA-unbound fraction (r = -0.25, p = 0.29) (**Fig. S6F**). Whether this inverse relationship reflects ecological interactions between MB and *Akkermansia*, compositional effects, or differences in IgA-mediated recognition remains to be determined. Collectively, these data indicate that colonization with the MB consortium elicits immune recognition that can differ between clusters, and that neither IgA binding nor the presence of IgA peptidase genes consistently predicts MB colonization success.

## Discussion

Muribaculaceae are among the most prevalent bacterial families in the mammalian gut, yet until recently they have remained largely inaccessible to experimental investigation. Here, we establish a collection of cultured MB isolates with genomic diversity and demonstrate their robust colonization in an established complex microbiota. Combined with comparative genomics and *in vivo* phenotyping, this study provides a foundation for dissecting the ecological and functional diversity within this important bacterial family.

Stable introduction of individual bacterial species into animals and humans with a complex microbiota is often limited by colonization resistance imposed by the resident microbial community^85^. For example, probiotics rarely engraft in humans, and successful engraftment of probiotic strains in animal models may require microbiota disruption or establishment of a specific metabolic niche to outcompete similar resident species^16,86–88^. In contrast, multiple strains of the MB consortium characterized here reproducibly established at high abundance in the intestinal microbiome of mice, in the absence of antibiotic or laxative-induced disruption. Importantly, the genomic diversity observed across our isolate collection (**Fig. 1C**) suggests that multiple MB species possess this capability and can co-exist in the gut. Defining the bacterial factors that enable this robust engraftment will be an important direction for future work and may provide broader insight into successful microbiota introduction strategies.

Among MB clusters in mice colonized from birth, abundance tracked α-glucan utilization capacity, and the two most abundant clusters carried markedly expanded GH13 repertoires. Access to starch is known to govern colonization success in the gut, where species such as *Ruminococcus bromii* acts as a keystone degrader of resistant starch and its absence limits fermentation by the wider community^89^. Our data are correlative, and we have not tested whether α-glucan utilization is necessary or sufficient for MB establishment. Targeted disruption of GH13 genes, or growth and competition assays on defined α-glucan substrates, would be required to establish a causal role and to determine whether this capacity confers an advantage specifically during early-life community assembly. Further, the variability of GH repertoires across MB clusters denotes some functional specialization in carbohydrate acquisition despite conservation of central metabolic outputs, and raises the possibility that distinct isolates may be differentially suited to catabolize dietary substrates and mucus-associated glycans.

Beyond colonization, our data indicate that MB is associated with changes in both the composition and metabolic output of the surrounding microbial community. Loss of MB was associated with reduced diversity of butyrate-producing bacteria together with reduced acetate, propionate, and butyrate concentrations (**Fig. 3A**). Consistent with their conserved genomic potential, MB re-introduction elicited partial restoration of the cecal pool of acetate and propionate, while butyrate concentrations remained low. The persistent butyrate deficiency in MB-Introduced mice coincided with a failure to restore butyrate-producing species (**Fig. 3F**), suggesting that MB contributes to acetate and propionate production while indirectly supporting butyrate production through its effects on the broader microbial community.

Importantly, the ecological consequences of MB loss may have implications for the broader microbial community in the gut. Multiple butyrate-producing taxa declined in MB-Naive mice compared to MB-Positive counterparts (**Fig. 3F**), including *Butyricicoccus* (Butyricicoccaceae), *Acetatifactor* (Lachnospiraceae), and *Anaerovorax* (Anaerovoracaceae)^90–92^. These observations are consistent with a growing body of literature demonstrating that microbial cross-feeding networks are required to sustain butyrate production, whereby primary fermenters support the growth and metabolism of butyrate-producing bacteria^47,93^. Our findings raise the possibility that MB similarly occupies an upstream ecological role that supports butyrate-producing species, although the specific metabolic interactions remain to be determined. The difference in which butyrate producers were present in the microbiome of MB-Positive and Naive mice suggests that the higher abundance of butyrate biosynthesis transcripts in MB-Positive mice may reflect differences in community membership, although transcriptional changes within shared taxa cannot be excluded. Likewise, MB are consistently depleted in human industrialized populations^94–96^, where reductions in butyrate-producing bacteria have also been reported^97^. Although our data do not establish a causal relationship between these observations, they raise the possibility that loss of MB may contribute to broader restructuring of microbial communities with downstream functional consequences.

Beyond reduced SCFA levels, MB-Naive mice had significant mucus thickness deficiencies when compared to CNV and MB-Positive counterparts. MB restoration was sufficient to increase colonic mucus thickness and epithelial coverage despite persistent deficits in the diversity of butyrate-producing bacteria, microbiome-derived butyrate biosynthesis, and broader microbial transcriptional programs. This dissociation indicates that restoration of mucus homeostasis can occur without complete recovery of the surrounding microbial ecosystem. Likewise, restoration occurred without changes in goblet cell numbers or expression of canonical mucus-associated genes (**Fig. 4D, 5D-F**), suggesting that MB influences mucus organization through mechanisms distinct from transcriptional regulation of mucus production. Given the extensive repertoire of mucin-active glycoside hydrolases encoded by MB isolates (**Fig. 1D**), together with elevated community-wide expression of these enzymes in MB-Positive microbiotas (**Fig. 1C, D**), MB may influence mucus architecture through modulation of glycan turnover or mucus remodeling^98^. Alternatively, the inverse association between MB and *Akkermansia* relative abundances (**Fig. 7I**) raises the possibility that interactions between these taxa could influence mucus integrity, given the well-established but context-dependent effects of *Akkermansia* on mucus degradation^99^. However, the specific bacterial activities responsible for these effects remain to be determined, particularly given the dual role of *Akkermansia* in both mucus turnover and maintenance of mucosal homeostasis^99^.

At the host transcriptome level, we observed minimal changes following MB introduction. The acute downregulation of genes such as *Cx3cr1* and *Csf1r*, which have been implicated in Crohn’s disease and DSS-induced colitis^100–102^, may reflect a transient suppression of pro-inflammatory pathways to restrict colonization-induced intestinal immune dysfunction (**Fig. 5C**). Contrary to the Th17-inducing effects of epithelial-adherent SFB or the enrichment of Tregs elicited by SCFA-producing Clostridia cluster XIVa^28,30,103^, MB introduction was not associated with substantial changes in the abundance of Th1, Th17, or Treg CD4^+^ T cell subsets in the mLN or lamina propria at either 3 or 21 days of colonization (**Fig. 6A-C**). Despite this, expression of cytokines and chemokines associated with innate immune antimicrobial preparedness were altered by lifelong MB colonization (**Fig. 6E**). Whether these changes are directly caused by MB or are a consequence of ecological shifts in the broader microbial community, and their functional relevance to infectious or autoimmune challenges, remains unknown.

The elevated levels of fecal sIgA and MB-specific IgA and population expansion of GC B and CD4^+^ Tfh cells in the mLN at day 21 post-MB introduction demonstrate immune recognition and adaptation to MB colonization (**Fig. 6D, 7A-C**). Although the *T. immunophila* MB isolate with sIgA-degrading capacity^10^ is not present in our consortium, gene sequences encoding for IgA peptidase were detected in 11 of the 16 MB isolates that engrafted *in vivo*, providing a plausible hypothetical mechanism for immune evasion via IgA degradation to facilitate colonization. Across independent trials with MB-Positive and MB-Introduced cohorts, IgA peptidase-encoding Cluster 7 was one of the most abundant members of the total MB population (**Figs. 1C, 2E, H,** and **S6C, D**), and the low IgA-binding scores (**Fig. 7E**) supported the hypothesis that members of this cluster may employ immune evasion strategies. However, this was neither necessary nor sufficient to explain colonization dynamics in other MB clusters. For example, members of Cluster 2 achieved similar levels of colonization as Cluster 7, but do not encode IgA peptidases and were enriched in the IgA-bound fraction of both MB-Positive and MB-Introduced mice. Further, IgA peptidase-encoding Clusters 3 and 6 had variable colonization success across cohorts with neutral or high IgA-binding scores. Collectively, our combined genomic and functional analyses generated the testable hypothesis that members of MB cluster 7 employ IgA peptidase-mediated immune evasion to achieve robust, stable colonization, while demonstrating that this is not a universal mechanism used by all successful MB colonizing strains.

Consistent with the inverse geographical correlation between MB prevalence and rates of autoimmune and chronic inflammatory disease in humans, pre-clinical disease models of colitis and type 1 diabetes have associated increased MB relative abundance with reduced inflammatory pathology^13,14^. In contrast, colonization with a defined MB isolate exacerbated inflammation and mortality in a model of bacterial sepsis^32^. Our data add an important element to this emerging body of literature by demonstrating that MB colonization by a consortium of isolates has limited effects on immune homeostasis. More importantly, the methods for cultivating genomically defined MB strains that readily colonize the murine intestinal tract provide a tractable system for dedicated *in vivo* testing of how members of this family, alone or in isolation, can be deliberately lost and introduced to address the unresolved mechanisms by which MB strains influence immunity and inflammation.

Together, these findings establish Muribaculaceae as a major contributor to gut microbial ecology and provide a foundation for future mechanistic studies of how this abundant bacterial family shapes microbiome function and host physiology. However, several limitations should be considered when interpreting these findings. Although MB colonization was sufficient to restore the mucus phenotype, many of the broader ecological changes identified here remain associative. In particular, the mechanisms linking MB to Clostridia persistence and microbial metabolic function remain unknown. Similarly, while MB colonization elicited reproducible innate and adaptive immune signatures, including increased populations of ILC2, Tfh and GC B cells and IgA production, the bacterial and host factors responsible for initiating these responses require further investigation. Moreover, because these studies were performed within a complex conventional microbiota, the ecological and immunological effects of MB are likely to depend on the composition of the surrounding microbial community. Future studies using defined microbial communities and individual MB isolates will therefore be important for resolving the direct bacterial interactions that underlie these phenotypes and for identifying the bacterial determinants and host pathways governing the impacts of MB colonization on immune homeostasis and in the context of infection and inflammation.

## Key Resource Table

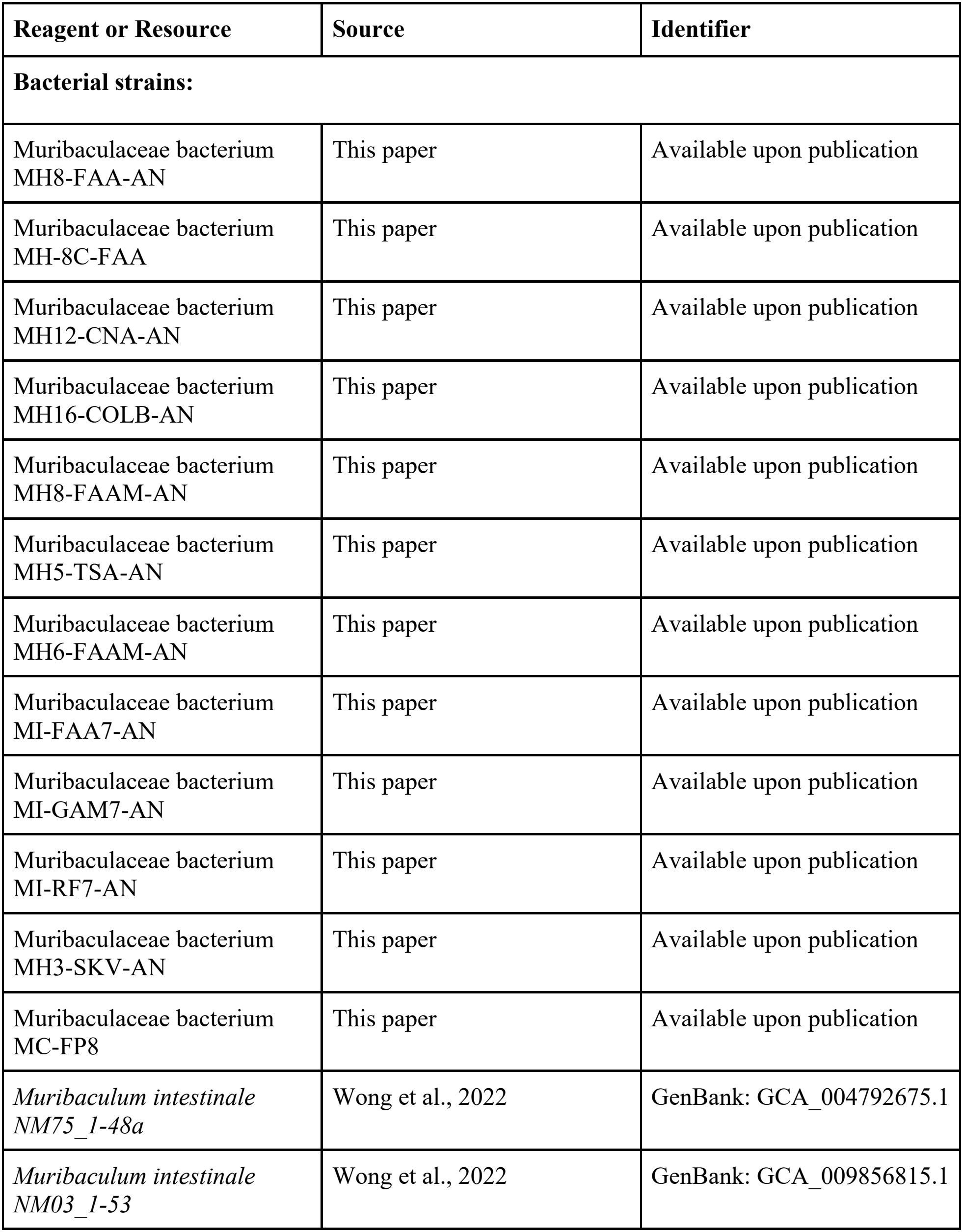
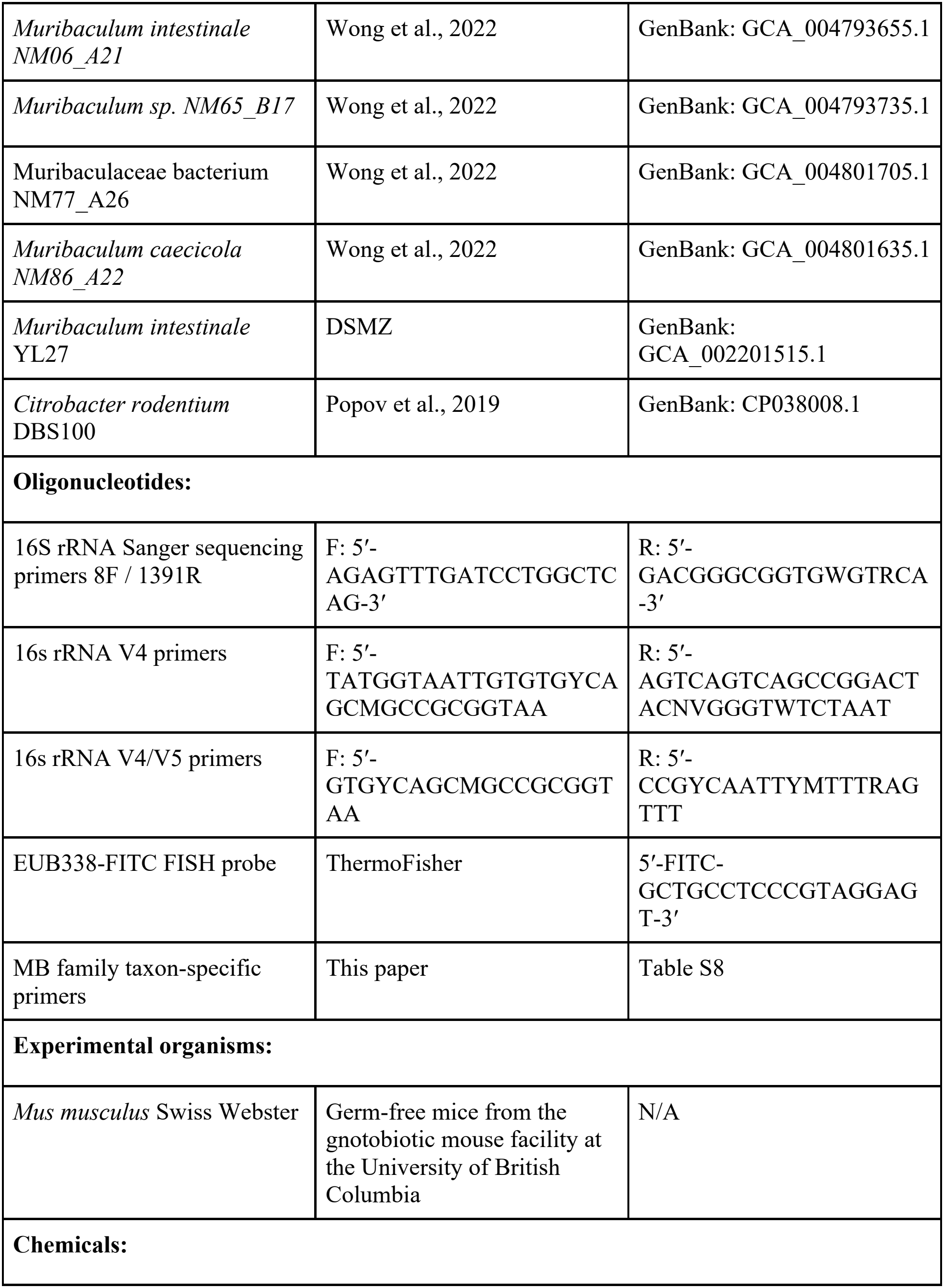
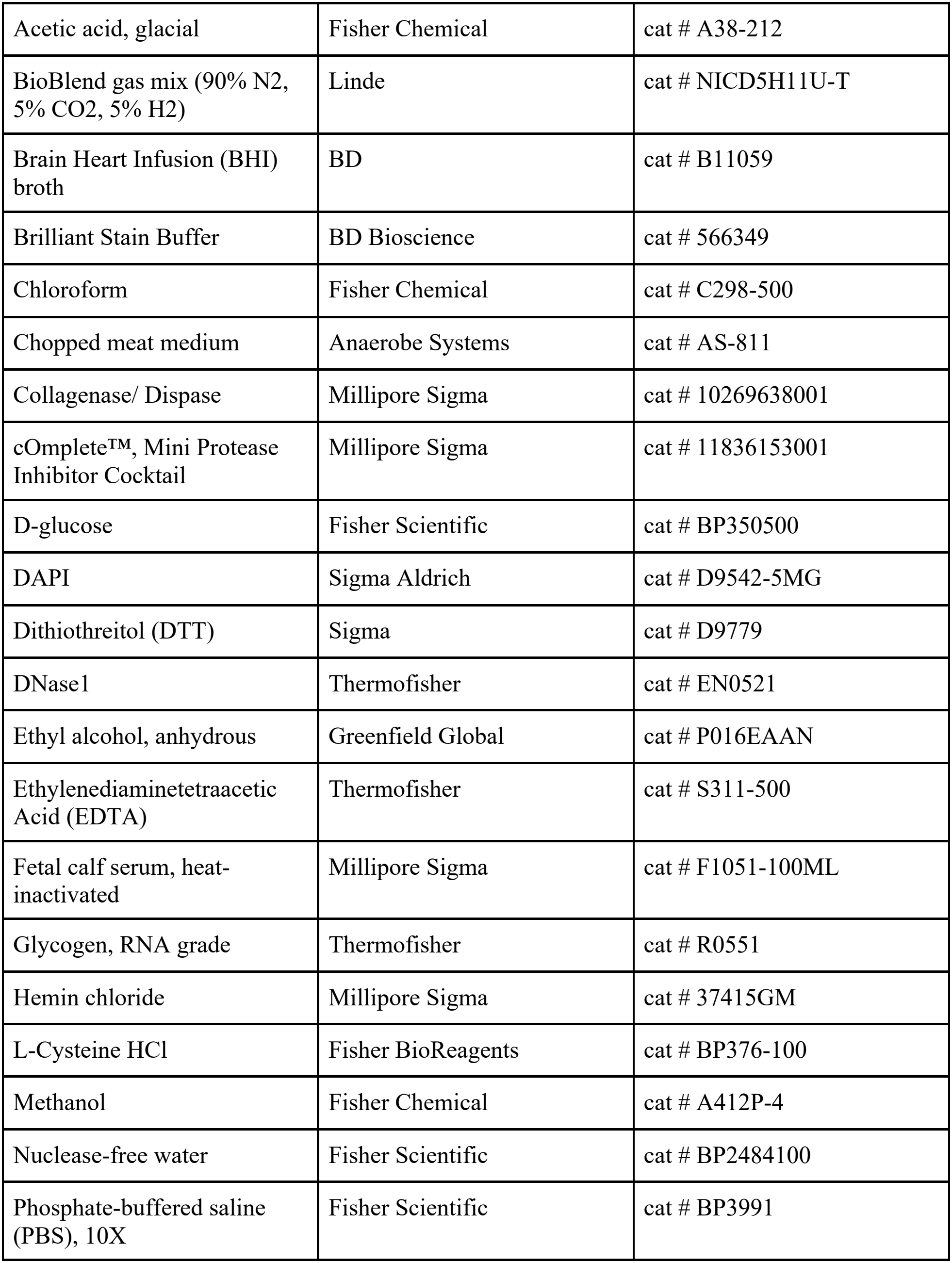
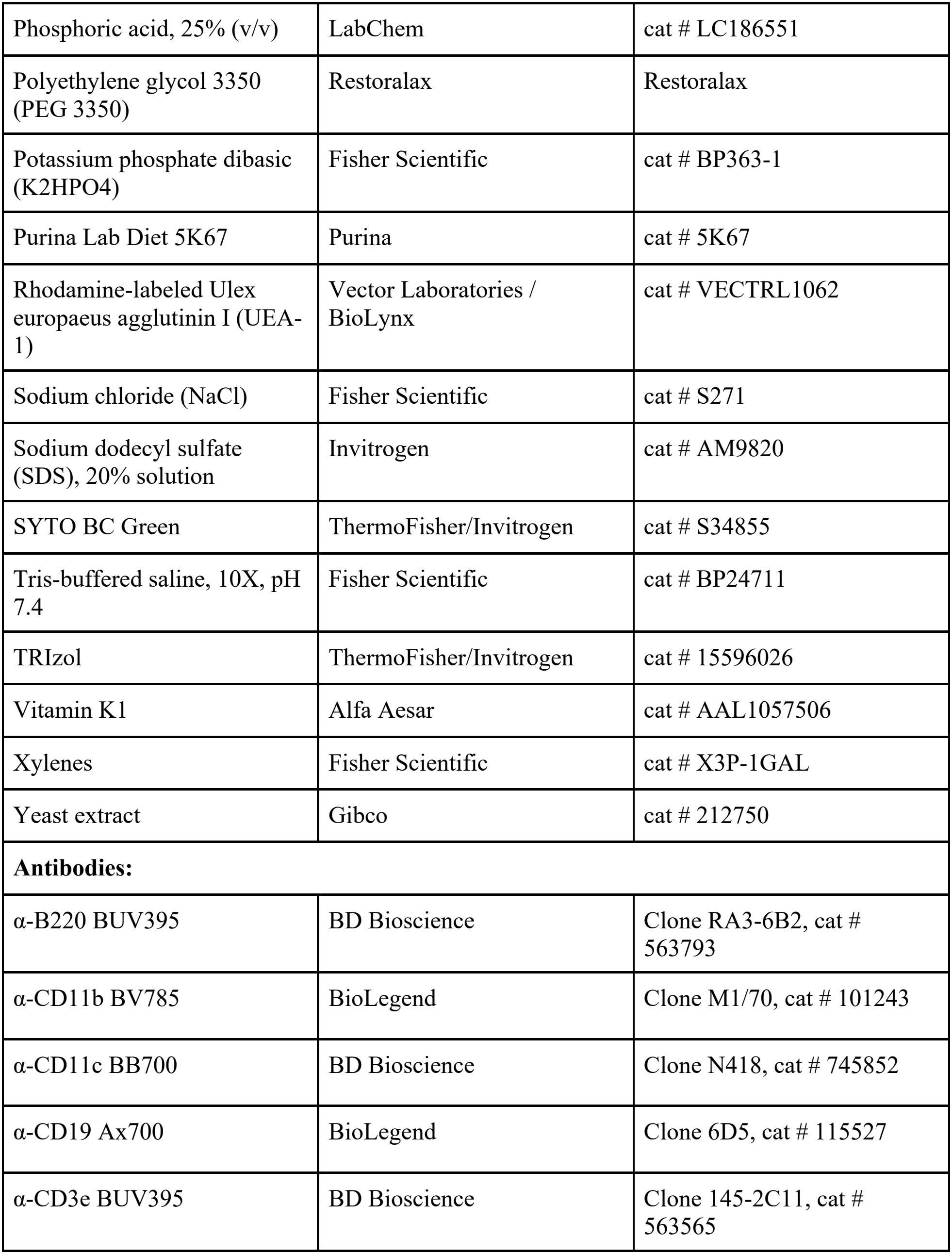
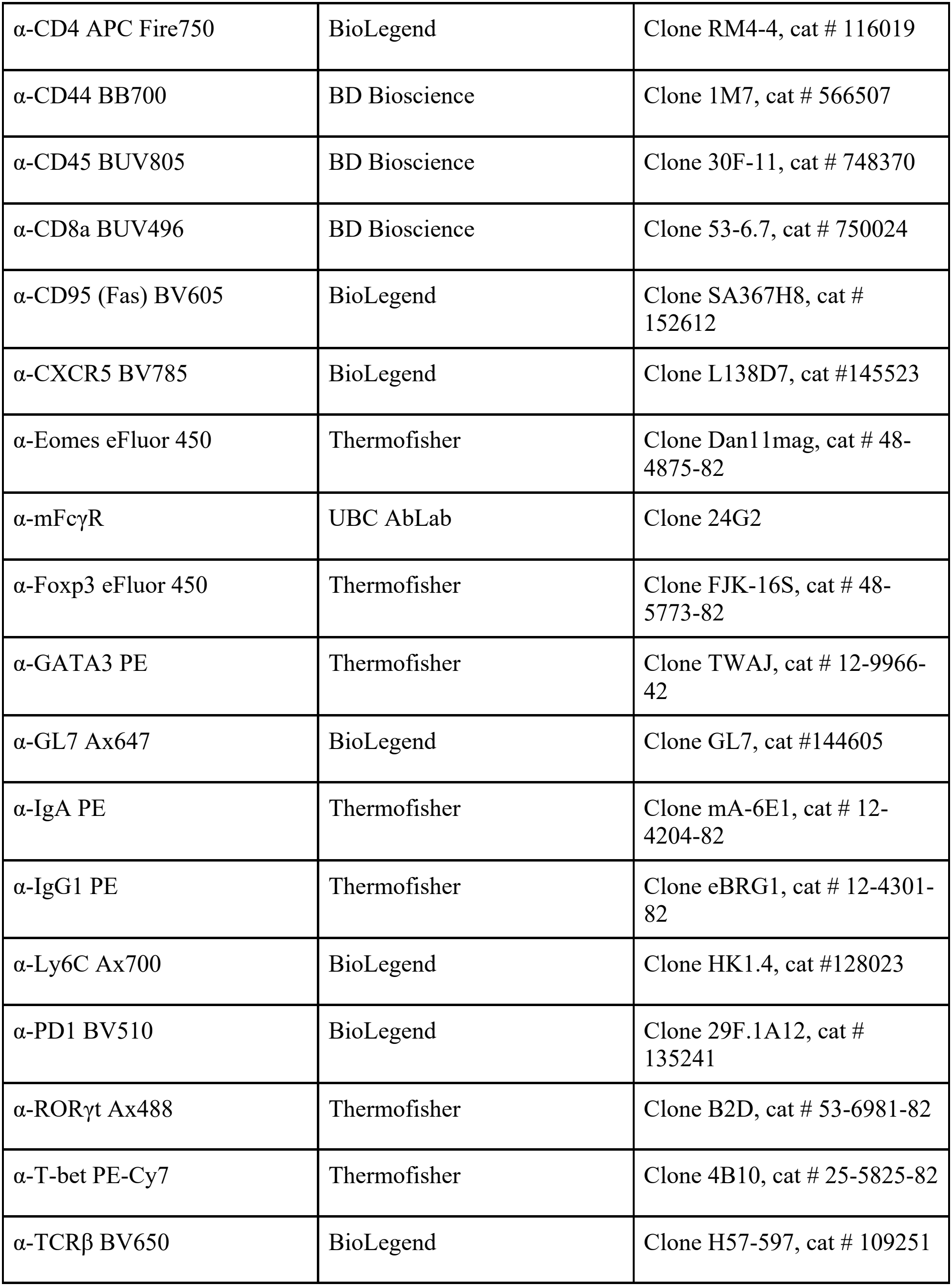
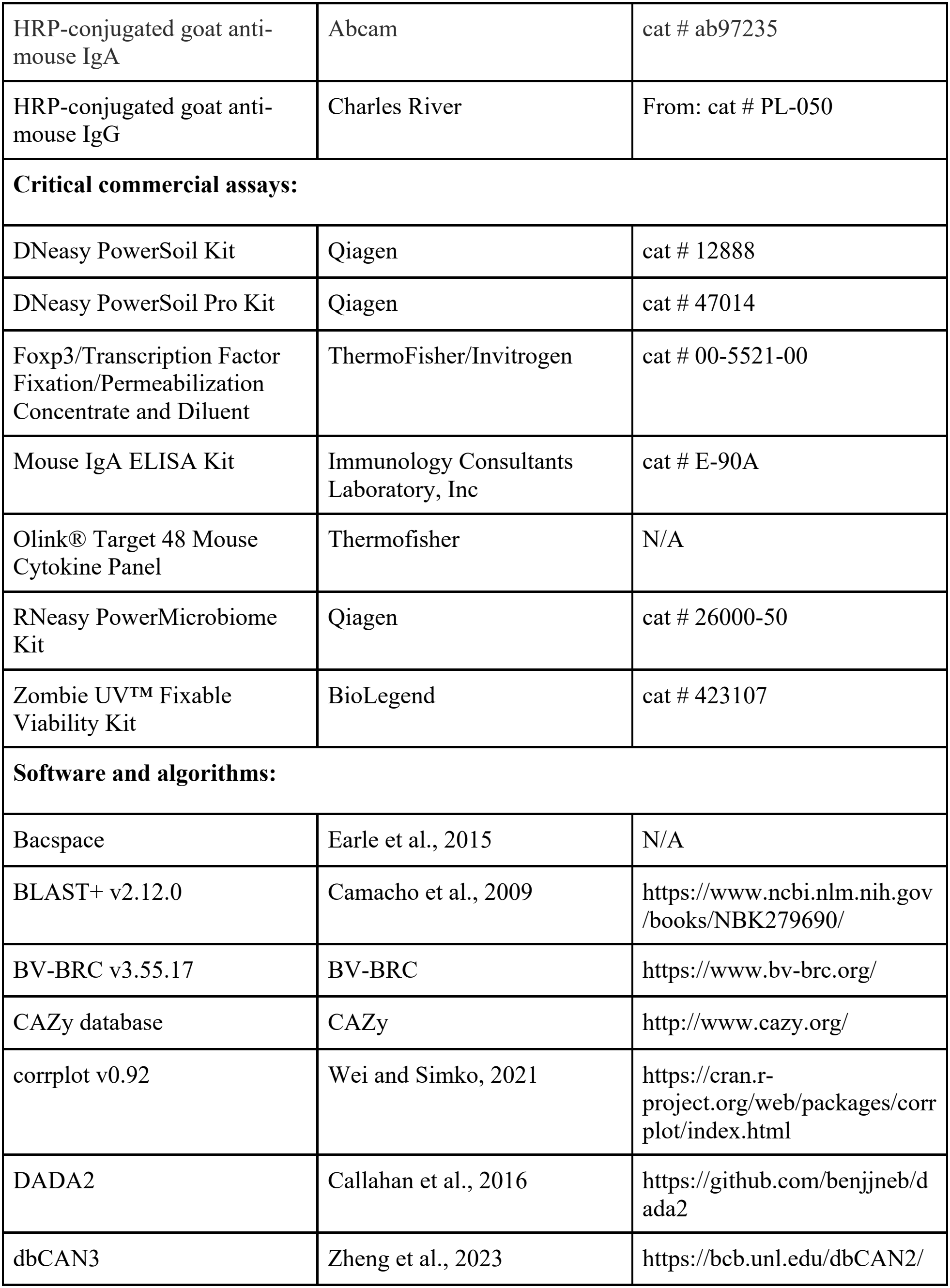
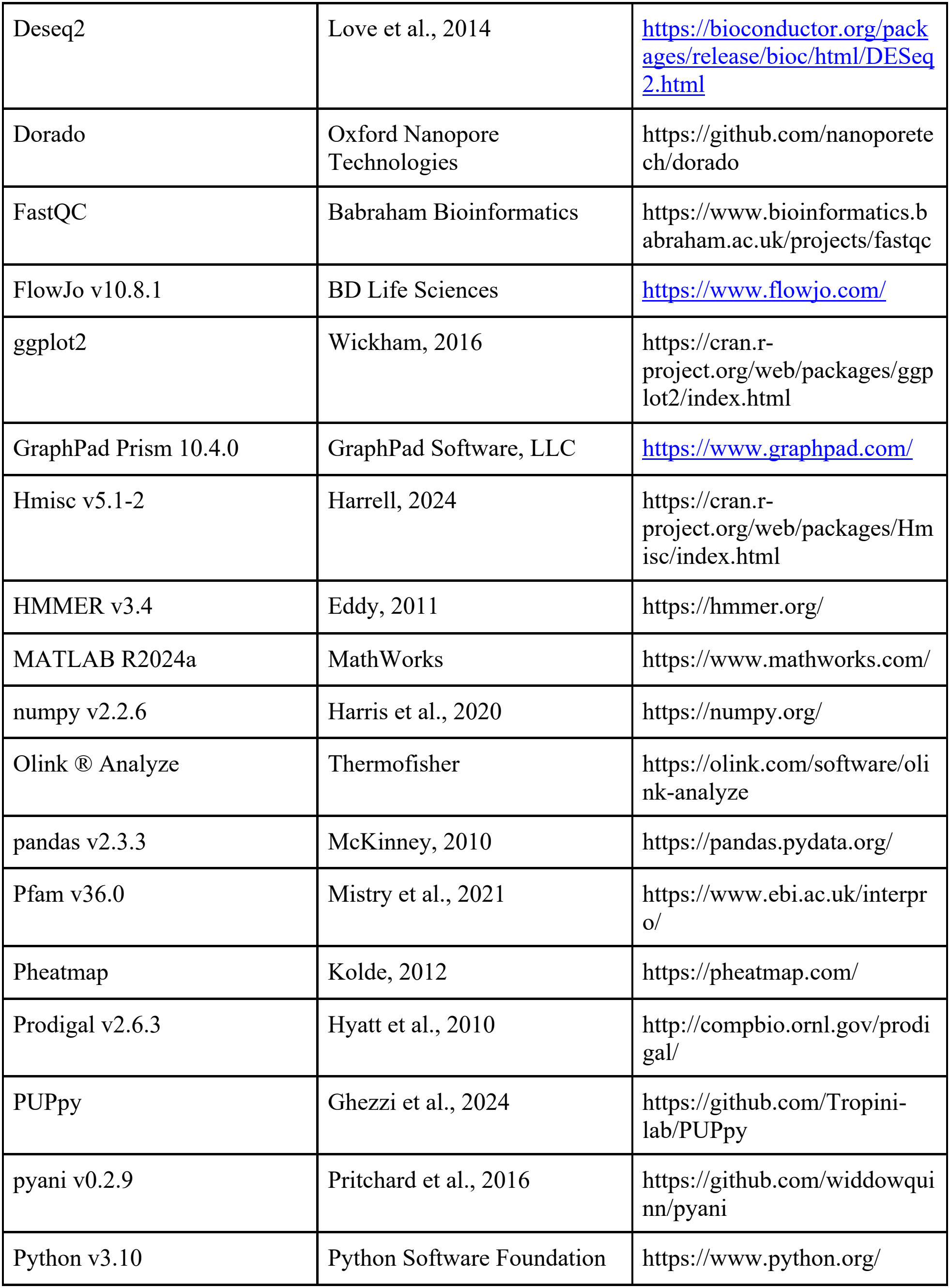
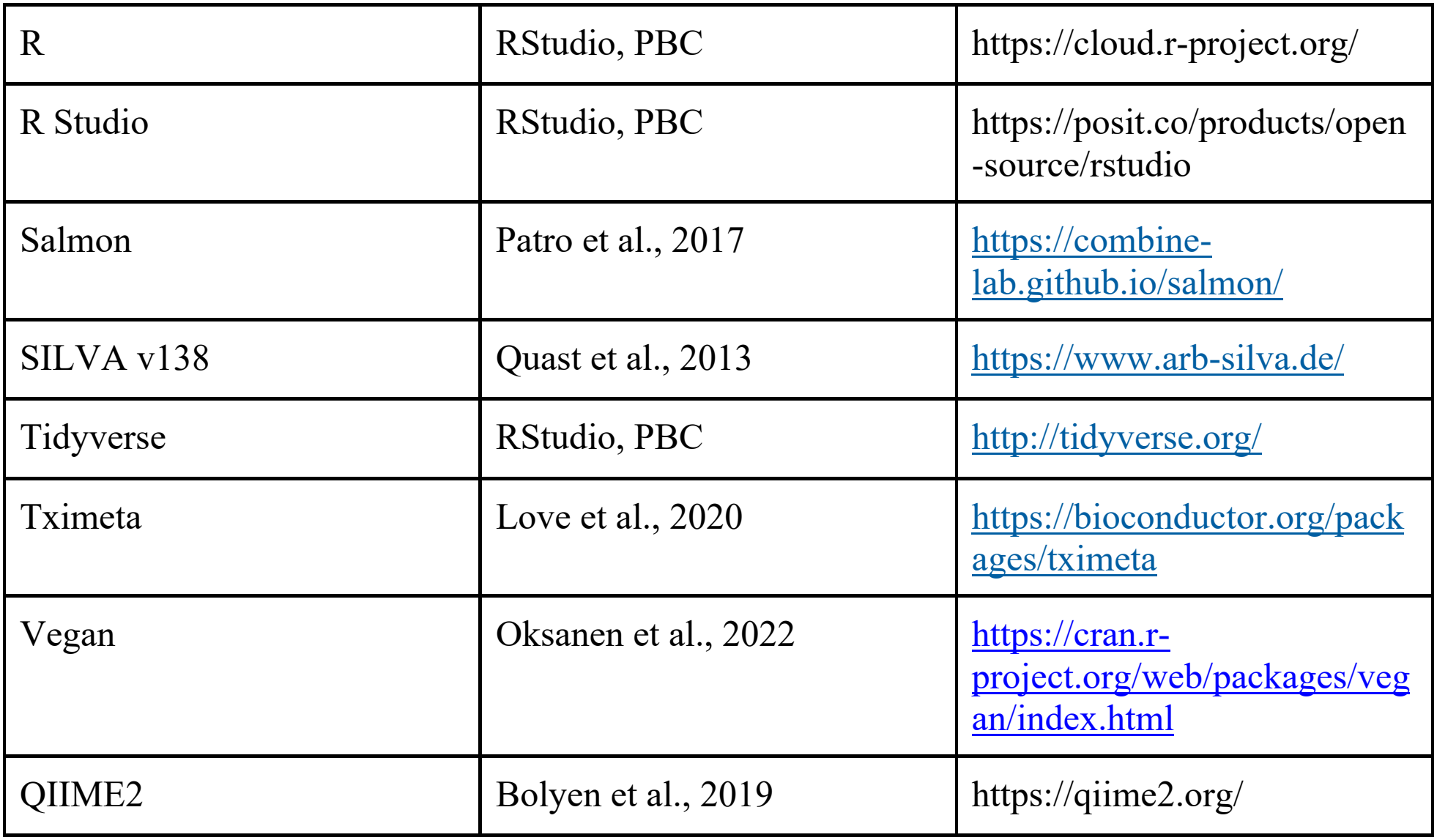

### Experimental Model and Subject Details

#### Bacteria

Nineteen MB isolates were obtained from three sources. Twelve isolates were cultured at the University of Guelph from mice: eight from a CD1 mouse, one from a C57BL/6 wild-type mouse, and three from a frozen fecal sample collected from an APC^min/+^Msh2^-/-^ mouse. Six additional isolates were obtained from the Collection of Inflammation-Associated Mouse Intestinal Bacteria (CIAMIB)^8^ under NCBI BioProject PRJNA474907. The remaining isolate, *Muribaculum intestinale* YL27, is the species type strain and was obtained from the DSMZ (DSM 28989; BioProject PRJNA289613). Information on isolate provenance, taxonomy, accession numbers, and genome statistics is provided in **Table S1**.

All MB bacterial isolates were grown in anaerobic conditions (90% N_2_, 5%CO_2_, 5%H_2_) at 37°C. Isolates were routinely cultured on Brain Heart Infusion (BHI) agar supplemented with 5% sheep blood (Hemostat Laboratories), 1 mg/L vitamin K1 (Alfa Aesar), 10 mg/L Hemin chloride (Millipore Sigma), and 0.5 g/L Cysteine-HCl (Fisher bioreagents) and in chopped meat liquid medium (CM, Anaerobe Systems). A subset of isolates were cultured on a modified BHI Agar with tryptic soy broth (15 g/L; Difco), yeast extract (5.0 g/L), K_2_HPO_4_ (2.5 g/L), *D*-glucose (0.5 g/L), and Na_2_CO_3_ (0.4 g/L) supplemented with hemin (1 mg/L), L-cysteine HCl (0.5 g/L), vitamin K1 (5.0 mg/L), and heat-inactivated fetal calf serum (3% v/v) (Sigma-Aldrich). All media were pre-reduced in the anaerobic chamber for at least 24 h before use. Culture conditions for individual isolates are provided in **Table S2**.

#### Mice

Animal experiments were performed in accordance with the Canadian Council on Animal Care guidelines following approval by the University of British Columbia Animal Care Committee (protocol A23-0015). Gnotobiotic and conventional (CNV) mice were generated from GF Swiss Webster (SW) colonies purchased from The Jackson Laboratory. CNV SW mice were generated from GF SW mice given an oral gavage of 200 µl of cecal contents from a healthy C57BL/6 CNV mouse purchased from The Jackson Laboratory resuspended in 5 mL 1X phosphate-buffered saline (PBS). All mice were maintained on an autoclaved standard diet (Purina Lab Diet 5K67) for the duration of the experiments. Housing rooms were maintained under a 14/10-h light/dark cycle, with temperature controlled at 20–22 °C and humidity at 40–70%.

To generate MB-Naive mice, 8-week-old conventionalized SW mice were treated with 15% (w/v) polyethylene glycol (PEG 3350, Restoralax) at a final osmolality of 255-265 mOsm/kg in drinking water for seven days. Mice received daily cage changes during the PEG treatment to reduce the chances of MB recolonization. Some of these MB-free animals were bred in gnotobiotic isolators, and offspring are referred to as “MB-Naive” (confirmed by MB-family level PCR and 16S rRNA gene sequencing).

Separate cohorts of MB-free mice were inoculated by oral gavage with 200 µl of a 1X PBS slurry containing 15 of the 19 MB isolates scraped off agar plates, and bred in gnotobiotic isolators to generate “MB-Positive” offspring. One or more isolates per cluster was represented in the inoculum, and cluster representation was assessed by 16S rRNA sequencing in MB-Positive offspring (see **Table S4** for details).

To generate MB-Introduced mice, MB-Naive mice were transferred out of isolators into ISOcage P-Bioexclusion (Techniplast) cages under constant high positive pressure, and inoculated by oral gavage with a 1X PBS slurry of MB isolates with similar cluster level coverage (**Table S4**) at 5 wks of age. Age- and sex-matched comparator MB-Naive and MB-Positive cohorts were transferred to ISOcages at the same time to control for environmental effects. Experiments included roughly equal numbers of male and female mice.

#### DNA extraction from fecal pellets, 16S rRNA library preparation and next-generation sequencing

Total DNA was extracted from fecal contents using the DNeasy 96 PowerSoil Pro QIAcube HT Kit (Qiagen Inc., Valencia, CA), according to the manufacturer’s instructions. DNA was submitted to the Gut4Health Microbiome Profiling Core for 16S library preparation, similar to the method previously described^104^. Briefly, the V4 region of the 16S rRNA gene was amplified with barcode primers containing the index sequences (F: 5′-TATGGTAATTGTGTGYCAGCMGCCGCGGTAA and R: 5′-AGTCAGTCAGCCGGACTACNVGGGTWTCTAAT) using a KAPA HiFi HotStart Real-time PCR Master Mix (Roche). PCR product amplification and concentration were monitored on a Bio-Rad CFT Connect Real-Time PCR system. Amplicon libraries were then purified, normalized, and pooled using the SequalPrep normalization plate (Applied Biosystems). Library concentrations were verified using a Qubit dsDNA high-sensitivity assay kit (Invitrogen) and KAPA Library Quantification Kit (Roche) following manufacturer details. The purified pooled libraries were submitted to UBC’s Bioinformatics and Sequencing Consortium. The DNA quality and quantity were verified using an Agilent high-sensitivity DNA kit (Agilent) on an Agilent 2100 Bioanalyzer. Sequencing was performed on the Illumina MiSeq v3 platform with 2 x 300 paired end-read chemistry.

Additional 16S sequencing was carried out at Biofactorial High Throughput Biology facility (Life Sciences Centre, UBC). A dual-indexing, one-step 10 ul PCR reaction (30 cycles) was performed on a LabCyte Access Workstation using Quanta repliQa HiFi ToughMix (QuantBio) with 1 ng input DNA and complete “fusion primers” that include Illumina Nextera adaptors with indices and specific regions targeting the V4/V5 region of the 16S rRNA genes^105^. Amplicons were quantified using a picogreen assay (Quant-iT™ PicoGreen™ dsDNA Assay Kit, ThermoFisher) and 2 ng of each product was pooled for subsequent cleanup using AmpureXP PCR cleanup protocol (Beckman). The pooled library was quantified using a picogreen assay and loaded onto an Illumina NextSeq2000 P1 600 cycle XLEAP Kit using manufacturer’s recommendations with 25% PhiX.

#### Assignment of Muribaculaceae ASVs to cultured isolate clusters

Full-length 16S rRNA gene sequences of the 19 MB isolates were obtained by Sanger sequencing using primers 8F and 1391R, and compiled into a reference FASTA file, which was used to construct a local nucleotide database with makeblastdb (BLAST+ v2.12.0; -dbtype nucl -parse_seqids). Amplicon sequence variants (ASVs) were resolved from V4 16S rRNA gene sequencing of fecal DNA as described above, and all ASVs assigned to the family Muribaculaceae were extracted and queried against the isolate database using blastn (BLAST+ v2.12.0; -outfmt 6 -perc_identity 90 -max_target_seqs 10). Each ASV was assigned to the isolate returning the highest-scoring alignment. Because 16S rRNA gene sequence similarity between isolates exceeded the resolution of the V3–V4 region, ASVs could be assigned only to groups of closely related isolates rather than to individual strains; these groups are referred to as clusters 1-9 throughout, and relative abundance is reported as the summed abundance of all ASVs assigned to each cluster. Cluster membership is defined in Figures 1C and S1A.

#### DNA extraction and whole-genome sequencing

Three isolates (MH12-CNA-AN, MH5-TSA-AN, and MI-RF7-AN) were sequenced using long reads. Genomic DNA was extracted from 1 mL of pelleted overnight culture using the DNeasy PowerSoil Pro Kit (Qiagen). For each isolate, 1 µg of purified DNA was submitted to Plasmidsaurus for Oxford Nanopore whole-genome sequencing. Amplification-free libraries were prepared using v14 chemistry and sequenced on R10.4.1 flow cells. Reads were basecalled with the Super-Accurate model in Dorado (github.com/nanoporetech/dorado).

The remaining nine isolates were sequenced as part of the Collection of Inflammation-Associated Mouse Intestinal Bacteria (CIAMIB) and processed by the Navarre laboratory at the University of Toronto as previously described^8^. Genomic DNA was extracted using the DNeasy PowerSoil Kit (Qiagen 12888) following the manufacturer’s instructions. Libraries were prepared using the Nextera XT DNA Library Preparation Kit (Illumina FC-131). Sequencing was performed in house on an Illumina MiniSeq, generating paired-end 151 bp reads.

#### Genome assembly, annotation and quality assessment

Long-read genome assemblies were generated by Plasmidsaurus. Reads were quality-filtered using Filtlong v0.2.1 (github.com/rrwick/Filtlong) and downsampled to approximately 100X coverage before assembly with Flye v2.9.1^106^, using parameters optimised for high-accuracy ONT reads. Assemblies were subsequently polished with Medaka v1.8.0 (github.com/nanoporetech/medaka). Assembly graphs were inspected using Bandage v0.8.1^107^, and genome annotations were generated with Bakta v1.11.0^108^ using database v6.0 (full).

MH12-CNA-AN and MI-RF7-AN each resolved into a single closed circular chromosome, with genome sizes of 2,996,126 bp and 3,655,116 bp and median sequencing depths of 74X and 102X, respectively. MH5-TSA-AN assembled into 11 contigs totalling 3,684,809 bp, at a median sequencing depth of 72X, with a largest contig of 1,981,525 bp. The Plasmidsaurus pipeline is documented at https://plasmidsaurus.com/technical-documentation/genome.

Short-read genome assemblies were generated using SPAdes v3.10.0^109^, with BayesHammer and MismatchCorrector enabled, through the PATRIC comprehensive genome analysis service^110^. Assemblies were evaluated using QUAST v2.3^111^ and annotated using the NCBI Prokaryotic Genome Annotation Pipeline^112^, as previously described^8^. These assemblies consisted of 68-378 contigs, with N50 values ranging from 13.8 to 383.0 kb.

Genome completeness and contamination were assessed for all 19 genomes using CheckM v1.0.18^113^ with the Bacteroidales marker set of 406 markers, run with default parameters through the KBase platform (UI Version 2.5.2)^114^. Estimated completeness ranged from 98.6 to 99.4% and contamination was below 2.2%, exceeding the MIMAG thresholds for a high-quality draft genome^115^ (**Table S1**).

#### Average nucleotide identity analysis

Pairwise average nucleotide identity was computed across all 19 genomes using the ANIm method implemented in pyani v0.2.9^116^. Both percentage identity and alignment coverage were retained for each pairwise comparison. Genomes sharing ≥95% ANI over ≥50% alignment coverage were assigned to the same species-level group. ANI outputs were imported into R v4.2.2^117^ and visualized using the ggplot2^118^ heatmap function.

#### Phylogenetic analysis

Phylogenetic trees were constructed using the BV-BRC Codon Tree service. For the 19 cultured MB isolates, 100 single-copy genes shared across all genomes were identified, allowing no deletions or duplications, and aligned with MAFFT, yielding 53,413 aligned amino acids and 160,239 aligned nucleotides (**Fig. S1A**). A second tree placed the isolates alongside the 50 genomes most closely related to *Muribaculum intestinale YL27*, for 70 genomes in total; of 1,000 single-copy genes requested, 45 were shared across all genomes, yielding 18,204 aligned amino acids and 54,612 aligned nucleotides (**Fig. S1B**). For both trees, the three codon positions and the concatenated amino acid alignment were treated as separate partitions (GTRCAT for each codon position, LG for proteins) in RAxML v8.2.12, with the protein substitution model selected automatically, and branch support estimated from 100 rounds of RAxML fast bootstrapping.

#### Genome Annotation and Protein Domain Analysis

Protein-coding genes were predicted from genome assemblies using Prodigal v2.6.3^119^. Protein domain annotations were performed using HMMER v3.4^120^ to search predicted proteins against the Pfam database v36.0^121^ for identification of protein families and functional domains. Searches were performed with hmmscan using Pfam gathering thresholds (--cut_ga), so that domain assignments followed the curated per-family cutoffs rather than a fixed E-value. Genomic features reported in Fig. 1C were called from the presence of their corresponding Pfam domains; the Pfam accessions used for each feature are listed in **Table S3**. Metabolic pathway analysis was performed using the BV-BRC v3.55.17 Comparative Systems tool^122^. Data analysis and visualization were conducted using Python v3.10 with pandas v2.3.3^123^ and numPy v2.2.6^124^, and R v4.4.2^117^ with tidyverse v2.0.0^125^.

#### Pangenome analysis

Protein-coding genes from all 19 isolate genomes were annotated through BV-BRC and exported as genome feature tables. Genes were grouped by PATRIC global protein family (PGFam) and a presence/absence matrix was constructed across the 19 genomes. PGFams present in all 19 genomes were classified as core, and those present in fewer than 19 as accessory; the accessory fraction was further divided into multi-genome families, present in 2 to 18 genomes, and singletons, present in a single genome (**Fig. S1C**). Each PGFam was additionally classified as annotated or hypothetical, with a family called hypothetical only when all of its member functions were annotated as hypothetical proteins. The same partitioning was applied to BV-BRC subsystem assignments to classify metabolic subsystems and pathways across the collection (**Fig. S1D**).

#### Glycoside hydrolase annotation

Glycoside hydrolase content was determined for the 19 isolate genomes and for two reference genomes obtained from NCBI: *Akkermansia muciniphila* Muc^T^ (NC_010655.1) and *Bacteroides thetaiotaomicron* VPI-5482 (AE015928.1). Coding sequences were predicted with Prodigal v2.6.3 and searched against the CAZy database using dbCAN3 v3.0.7. Hits were summarized by GH family and grouped by predicted target substrate.

#### Association between glycoside hydrolase content and MB cluster abundance

GH genes predicted in each isolate genome were grouped by predicted target substrate (α-glucan, plant glycan, host/mucin, and peptidoglycan). GH content was determined for all 19 isolates, and substrate capacity was expressed as the percentage of each genome’s total GH gene count assigned to each category rather than as raw gene counts. Because 16S rRNA gene sequence similarity limited resolution of colonization to the cluster level, GH content was compared with relative abundance at the cluster level. Cluster relative abundance was taken from the 16S rRNA gene sequencing data described above: for MB-Positive mice, the mean relative abundance across 13 samples at day 0; for MB-Introduced mice, the cage-mean relative abundance at day 21 post-introduction. Associations were assessed by two-sided Spearman rank correlation across the eight remaining clusters (n = 8 clusters, not individual animals), with p values obtained from the t approximation with n − 2 degrees of freedom.

#### Quantification of compositional dynamics in mouse fecal microbiota by 16S rRNA sequencing analysis

Raw reads were imported into QIIME2 v2021.11^126^ for analysis. Read quality was assessed using FastQC v0.12.1^127^, and reads were processed using DADA2^128^, after which primers were removed, and paired-end reads were trimmed at a phred quality score below 30 and merged. Samples were rarefied to 5,000 reads per sample prior to diversity analysis. The ASVs output by DADA2 was classified using the SILVA v138-trained classifier^129^, and relative abundance at different taxa levels was calculated. Bacterial taxonomy follows the nomenclature used by SILVA. Data visualization was performed using the sequence outputs generated and imported into R v4.2.2^117^ and modified with tidyverse^125^. Figures were plotted with ggplot2^118^ packages or created using GraphPad Prism (GraphPad Software, La Jolla, California, USA).

#### Identification of butyrate-producing taxa from 16S rRNA gene sequences

Butyrate-producing taxa were identified by phylogenetic placement against the reference set^44^ comprising 1,556 gut genomes screened for the complete acetyl-CoA butyrate synthesis pathway (github.com/ag-vital/predict_SCFA_producers). ASV representative sequences were placed into the reference tree with place_seqs.py, and pathway presence was predicted by hidden-state prediction with hsp.py using the empirical probability method, with the nearest-sequenced-taxon index recorded for each ASV (PICRUSt2 v2.5.2^43^). ASVs that could not be aligned to the reference profile were treated as missing. An ASV was called an acetyl-CoA carrier where the predicted probability exceeded 0.5. All 94 Muribaculaceae ASVs were assigned as pathway-negative.

Carrier ASVs were aggregated to distinct full SILVA taxonomy strings, referred to as lineages, and Muribaculaceae were excluded. For each mouse we calculated the combined relative abundance of carrier lineages and the number of distinct carrier lineages, the latter as Hurlbert analytic expected richness at a common depth of 7051 reads. Prevalence was calculated as the proportion of mice in each group carrying each lineage. Group differences were assessed by Kruskal-Wallis test followed by pairwise two-sided Wilcoxon rank-sum tests with Benjamini-Hochberg correction across the three comparisons.

Carrier abundance was additionally assessed with ANCOM-BC2^45^ (v2.14.0). Carrier ASV counts were summed into a single group and tax_level was set to NULL. Treatment group was the sole fixed effect with MB-Positive as the reference level, structural zeros were identified on the group variable, p-values were adjusted by the Benjamini-Hochberg procedure, and pairwise directional tests were controlled for mixed directional false discovery rate.

#### MB family-specific primers

MB family-specific primers were designed and validated as described previously^130^. Briefly, PUPpy was used to identify a coding sequence shared by all Muribaculaceae members of a defined input community of 167 gut commensals from the Tropini Strain Library and absent from the remaining members. Because this sequence differs by a few base pairs between isolates, separate primer pairs were designed against representative isolates from each species-level cluster (**Table S8**) and combined into a single pooled reaction, so that amplification reports MB presence at the family level rather than discriminating between isolates. The pooled cocktail amplifies all 19 isolates in the collection. Reactions contained 7.5 µL of 2× DreamTaq Green PCR Master Mix (Thermo Fisher), 5 µL of nuclease-free water, 0.75 µL each of forward and reverse primers (340 nM final concentration) and 1 µL of DNA template, and were run on a C1000 Touch Thermal Cycler (Bio-Rad) as follows: 98°C for 2 min; 40 cycles of 98°C for 30 s, primer-specific annealing temperature for 30 s and 72°C for 15 s; 72°C for 5 min. Products (8 µL) were separated on a 1.5% agarose gel stained with SYBR Safe (Invitrogen) at 90 V for 60 min. Specificity of the cocktail against Muribaculaceae-depleted and Muribaculaceae-positive conventional mouse communities is shown in Ghezzi *et al*.^130^ (**Fig. S1-S3**, **Table S7**).

#### Volatile fatty acid extraction and measurement

Volatile fatty acids (VFA) were extracted from approximately 50-100 mg of cecal contents. Cecal content mass was recorded for each sample to calculate VFA levels per gram of content. Samples were mixed with 0.8 ml of 25% phosphoric acid (LabChem) and homogenized by vortexing. Samples were then centrifuged at 15,000 × g for 10 min at 4° C, supernatant removed and centrifuged at 15,000 × g for 10 min at 4° C, and the supernatant removed a second time. The resulting 0.8 ml of supernatant was filtered through a 0.45 µm filter (Fisher), mixed with 0.2 ml of an internal standard solution containing 24.5 mmol/L isocaproic acid (300 µl isocaproic acid, 20 ml of 25% phosphoric acid and brought up to 100 ml with Deionized Ultra-Filtered water in a gas chromatography vial (12 × 32 mm, Thermo Scientific)). VFAs (acetic acid, propanoic acid, isobutyric acid, butyric acid, isovaleric acid, and valeric acid) were quantified using gas chromatography-mass spectrometry as previously described^131^ at Agriculture, Food and Nutritional Science Labs at the University of Alberta, Canada.

### Microbiome RNA extraction from cecal contents, transcriptomic sequencing, and analysis

Total RNA was extracted from mouse cecal contents using the RNeasy PowerMicrobiome Kit (Qiagen) according to the manufacturer’s instructions. Extracted RNA was sent to the Sequencing and Bioinformatics Consortium at the University of British Columbia for library preparation and sequencing on an Illumina NextSeq 2000, where paired-end 150 bp reads were generated.

Reads were checked for sequencing quality using FastQC v0.12.1^127^ and then trimmed and filtered using fastp v1.3.2^132^, and read pairs were re-synchronised using repair.sh from BBMap v39.81^133^. Ribosomal reads were removed computationally from the data using SortMeRNA v4.3.7117^134^.

Reads were co-assembled by group, five samples per group, with MEGAHIT^135^, and genes were predicted with Prodigal v2.6.3^119^ and annotated for taxonomy, KEGG orthology, COG and Pfam using SqueezeMeta v1.6.2^136^ in coassembly mode. Metagenome-assembled genomes recovered by SqueezeMeta were dereplicated across the three groups using dRep v3.6.2^137^ and concatenated into a single reference. Reads were mapped to this reference with Bowtie2 v2.5.5^138^ and counted per gene using featureCounts, Subread v2.1.1^139^. Gene counts were analyzed with DESeq2^140^. Counts were normalized using the DESeq2 median of ratios method (n = 5 mice per group). Sample-to-sample distances were calculated and used to generate a principal component plot, which shows the samples spanned by their first two principal components. The normalized counts were analyzed for differential abundance between each comparison (MB-Positive to MB-Naive, MB-Positive to MB-Introduced, MB-Introduced to MB-Naive). Log_2_ fold changes were not shrunken. Genes were counted as significantly higher or lower at an adjusted p-value (Benjamini-Hochberg FDR corrected) of less than 0.05 and an absolute log_2_ fold change (|log_2_FC|) greater than 1.5. Data visualization was done using the tidyverse^125^ and ggplot2^118^ packages in R.

Profile hidden Markov models (pHMMs) of known butyrate biosynthesis genes were generated from sequences obtained from Vital et al., (2017)^141^ using the hmmbuild function from HMMER v3.4^120^. All predicted gene sequences were searched against the pHMMs using the hmmsearch function from HMMER v3.4^120^ with an E-value threshold of 0.05, and 141 genes matched at least one pHMM. Genes were assigned to the acetyl-CoA, lysine, glutarate or 4-aminobutyrate pathway. The acetyl-CoA pathway included thl, bhbd, cro, ptb, buk and but, together with bcd, etfA and etfB, which encode the butyryl-CoA dehydrogenase electron-transferring flavoprotein complex shared by all pathways and counted with the acetyl-CoA pathway by Vital et al. The lysine pathway included kamA, kamD, kamE, kdd, kce, kal, atoA and atoD. The glutarate pathway included gctA, gctB, hgCoAdA, hgCoAdB, hgCoAdC, gcdA and gcdB. The 4-aminobutyrate pathway included abfH, abfD, 4hbt, cat2 and sucD. Five genes matched pHMMs from more than one pathway and were assigned using the neighbouring genes on the same contig and the KEGG annotation. One CoA-transferase gene directly downstream of etfA, etfB, bcd, hbd, crt and thl was assigned to the acetyl-CoA pathway, two adjacent genes annotated as atoD and atoA were assigned to the lysine pathway, and one gene annotated as cat2 was assigned to the 4-aminobutyrate pathway. This left 139 genes (72 acetyl-CoA, 15 lysine, 34 glutarate and 18 4-aminobutyrate). The number of genes significantly higher and lower in each comparison was counted for each pathway.

For mucin glycoside hydrolase (GH) genes, all gene sequences were aligned to the Carbohydrate Active Enzymes database (CAZy, http://www.cazy.org/) pHMMs^142^ using dbCAN3 v3.0.7^143^. Mucolytic GHs were defined as GHs identified by Glover et al., (2022)^144^, identifying genes annotated to mucolytic GHs.

#### Tissue collection and imaging

Half-centimeter sections of the proximal colon containing a fecal pellet were collected into Simport Scientific Histosette Tissue Processing/Embedding Cassette (Fisher Scientific) and placed into fresh methanol-Carnoy solution: 60% methanol (Fisher Chemical), 30% chloroform (Fisher Chemical), 10% glacial acetic acid (Fisher Chemical) and fixed for 3 hours up to 14 days as previously described^145^. Following this, tissue cassettes were washed in dry methanol (2 times, 30 minutes each), absolute ethanol (2 times, 20 minutes each), and xylene (2 times, 15 minutes each). Subsequently, the cassettes were submerged in melted paraffin wax at 60°C. After two hours at 60°C, cassettes were removed from the wax and stored at room temperature. Tissue samples were sectioned into 4 or 5 µm sections using a microtome and adhered to glass slides.

Fluorescence in situ hybridization (FISH) staining was performed as previously described^145–147^. Briefly, tissue section slides were dewaxed by 2 incubations in xylene (at 60°C, 10 minutes each). Slides were incubated in 99.5% ethanol for 5 minutes and air dried. A circle was drawn around the tissue using a PAP liquid blocker pen (Vector Laboratories). Hybridization solution [50 µl of 20 mm Tris-HCl, pH 7.4 (Thermo Scientific); 0.9 M NaCl (Fisher Chemical); 0.01%-0.1% (w/v) sodium dodecylsulfate (Invitrogen) in nuclease-free water (Fisher bioreagents)] was prewarmed to 50°C, mixed with 0.5 µl of EUB338-FITC FISH probe [5 ’-FITC-GCTGCCTCCCGTAGGAGT-3 ’] (ThermoFisher, 1 µg/µl) and added dropwise to the sections on the slide (20 µl/slide with two sections). Tissue sections were overlaid with a plastic coverslip (Grace Bio-Labs HybriSlip™ hybridization cover, 22 mm × 22 mm × 0.25 mm, Sigma Aldrich) and incubated in a humid chamber at 45-50°C for 3 hours. The coverslips were removed, and slides were incubated in pre-warmed FISH washing buffer (20 mm Tris-HCl, pH 7.4; 0.9 M NaCl) at 50°C for 10–20 minutes. Slides were washed in 1X PBS (Fisher bioreagents), then 1 µl DAPI (Sigma Aldrich) in 100 µl 1X PBS (final 10 μg/ml) supplemented with 1:50 mucus stain Rhodamine-labeled Ulex Europaeus Agglutinin I (UEA-1) (Vector Laboratories) was added to the tissue sections and incubated at 4°C for 45 minutes. Sections were washed three times with 1X PBS before mounting with Prolong anti-fade mounting media and glass coverslips. Images were collected on a Zeiss LSM 880 confocal microscope with embedded ZEN 2012 software.

#### Quantification of Mucus Intensity in the Proximal Colon

Mucus layer thickness and epithelial coverage were quantified from confocal fluorescence images using BacSpace^146^ and a custom MATLAB script as previously described^16^. Briefly, for each image the epithelial boundary and outer boundary of the mucus layer were manually defined in BacSpace using the DAPI and UEA-1 channels, respectively (**Fig. S4A**). Mean mucus thickness was calculated as the area enclosed between the epithelial and outer mucus boundaries divided by the length of the epithelial boundary. Mucus coverage was calculated as the percentage of the epithelial boundary with >5 µm of UEA-1-stained mucus extending toward the lumen. For each mouse, measurements from three distinct images were averaged to obtain a single value for mucus thickness and coverage. Images were blinded to treatment group before analysis. Each image was between 372 µm to 1756 µm, with an average image length of 895 µm. The mucus thickness for each treatment group was then normalized to the average mucus thickness of the conventional group.

#### Alcian blue staining and goblet cell quantification

Embedded tissues were sectioned and stained with Alcian blue by BC Children’s Hospital Research Institute Hisology Core and the UBC Animal Care Services Diagnostic & Research Histology Laboratory. Alcian blue-stained slides were digitized in brightfield mode on a 3DHISTECH Pannoramic MIDI II slide scanner at 20X magnification and analyzed in SlideViewer (3DHISTECH). Goblet cells in the proximal colon were quantified by two independent researchers using deidentified slides. In three non-adjacent fields of view, Alcian blue-positive goblet cells in five intact, longitudinally oriented crypts were marked with the SlideViewer counter tool; obliquely sectioned crypts were excluded. The mean of the three “goblet cells per five crypts” value was recorded for that animal, and each animal was treated as a single biological replicate. Independent counts for each biological sample were averaged.

#### Leukocyte isolation and single cell suspension generation

Single cell leukocyte suspensions from mesenteric lymph nodes (mLNs) were prepared by mechanical dissociation and passage through a 70μm nylon mesh. Intestinal leukocytes were isolated as previously described^148^ with modifications. Briefly, small and large intestinal samples were cut longitudinally, washed clean of contents using ice cold PBS, and placed in cold cell culture medium. Small intestinal Peyer’s patches were not removed. Epithelial strip buffer (PBS containing 5% newborn calf serum, 1mM DTT, and 1mM EDTA) was used to remove epithelial cells via shaking incubation at 37°C for 25 minutes. Subsequent digestion was performed using a digest buffer (RPMI or DMEM media with 2% newborn calf serum, 0.5 mg/ml Collagenase/ Dispase and 0.02 mg/ml DNase1) via shaking incubation at 37°C for 30 minutes. Following digest, supernatant and tissue were poured over a 70μm nylon mesh to extract leukocytes.

#### Leukocyte flow cytometry

Cells were washed with cold PBS prior to staining with Zombie UV™ Fixable Viability dye (BioLegend) for 15 minutes at 4°C in the dark. Subsequently, cells were washed with fluorescence activated cell sorting (FACS) buffer and incubated with 2 g/mL α-mFcγR (clone 24G2, AbLab) for 5 minutes at 4°C. Following Fc-block, pre-determined concentrations of fluorophore-labelled antibodies were added for a final volume of 100 µL of Fc-block and antibodies in FACS buffer. Wells were mixed and incubated for 30 minutes at 4°C in the dark. If intracellular staining was performed, cells were incubated with Foxp3/Transcription Factor Fixation/Permeabilization buffer (eBioscience/ThermoFisher) for at least 30 minutes (up to overnight) at 4°C in the dark, followed by 2 washes with permeabilization buffer. Fluorophore-labelled antibodies for intracellular targets were diluted in 100 µL permeabilization buffer per well and incubated with cells for 40 minutes at room temperature in the dark prior to final resuspension in FACS buffer. Samples were run on a LX CytoFLEX U-V-B-Y-R-I (BD Biosciences) flow cytometer. Analysis was performed using FlowJo v10.8.1 (BD Life Sciences).

#### Proteomics

Cheek bleeds were performed on MB-Naive and MB-Positive mice. Serum was separated from red blood cells via centrifugation and stored at -80°C until use. Protein biomarker analysis was performed with a Proximity Extension Assay (PEA) using the Olink^®^ Target 48 Mouse Cytokine panel run on a Signature Q100 from Thermofisher. Proteomics data was analyzed with the Olink^®^ Analyze package in R (https://olink.com/software/olink-analyze). PERMANOVA (999 permutations) was performed using the vegan package^149^ in R on Euclidean distances.

#### Bulk tissue extraction for host RNAseq

Snap frozen tissue was added to pre-weighed tubes of 1 mL TRIzol at 4°C and homogenized at RT for 6 minutes at 30 Hz. Samples were left at RT for 5 minutes for precipitates to settle. 200 µL of chloroform was subsequently added and the mixture incubated for 3 minutes at RT. Samples were centrifuged at 12,000 × g for 15 minutes at 4°C. The upper aqueous phase was carefully transferred to a new tube, and the chloroform extraction and centrifugation repeated once. To facilitate visualization of the pellet during precipitation, 10 µg of RNase-free glycogen (ThermoFisher) was added. The aqueous phase was then mixed with 500 µL of isopropanol stored at –20°C, incubated for 10 minutes at RT, and centrifuged at 12,000 × g for 10 minutes at 4°C. The supernatant was discarded, and the resulting pellet resuspended in 1 mL of 75% ethanol stored at 4°C. After vortexing, the samples were centrifuged at 12,000 × g for 5 minutes at 4°C. This ethanol wash was repeated twice. The pellet was then air-dried for 20 minutes, resuspended in 20 µL of dH₂O, and stored at –70°C until sequencing.

#### Host RNAseq analysis

RNA sample quality control was assessed using the Agilent 2100 Bioanalyzer to determine RNA purity and concentration. Samples with an RNA integrity number (RIN) greater than 6.7 were selected for downstream processing. Library preparation was performed according to the Illumina Stranded mRNA Prep protocol (Illumina), and sequencing was carried out on the Illumina NextSeq2000 platform to generate paired-end 59 bp × 59 bp reads. Library preparation and sequencing were completed at the UBC SBME Sequencing (UBC SBME-Seq) core facility. Sequencing output (FASTQ files) was processed using Salmon Aligner v1.10.1^150^, with reads mapped to an index constructed from the GRCm38 mouse transcriptome assembly and incorporating decoy sequences generated with SalmonTools^150^.

Differential gene expression analysis was performed with R on mapped and aligned file outputs from Salmon. The tximeta package^151^ was used to convert transcript quantifications to Ensembl mouse transcriptome gene counts. DESeq2^140^ was used for variance stabilization, log transformation, batch correction, PCA, and differential gene expression analysis. Gene counts were extracted from the DESeq2 stabilized and batch corrected expression data. Heatmaps were generated with the pheatmap function^152^ with samples organized by group, and genes were hierarchically clustered using Euclidean distance by Ward’s method. Heatmap data show mean-normalized batch-corrected expression values. Criteria for significance throughout RNA analyses were: log_2_ fold change > or < 1, p < 0.05, and base mean > 20. All p-values were adjusted for multiple comparisons using FDR cutoff of 0.05 (5%) and the BH method.

#### Total IgA ELISAs

Total IgA ELISAs were performed using a commercially available kit from Immunology Consultants Laboratory (ICL). Mouse fecal samples were weighed, homogenized in 1mL of PBS, and centrifuged (10,000 g x 10 min at 4°C) to remove debris. Standards (0–400 ng/mL) and fecal samples (1:10 dilution in block buffer) were assayed in duplicate (100 μL/well) using a multichannel pipette to minimize loading variability. Pre-coated ELISA micro plates were incubated at room temperature for 60 min, washed four times with buffer, and incubated with 100 μL of enzyme–antibody conjugate for 30 min in the dark. After washing, 100 μL of TMB (3,3’,5,5’-tetramethylbenzidine) substrate was added and developed for 10 min at room temperature before the addition of 100 μL stop solution. Absorbance was measured at 450 nm within 30 min using a calibrated plate reader. Fecal IgA concentration was extrapolated from a standard curve and normalized to pellet weight.

#### MB-Specific IgA and IgG Serum ELISAs

Serum was separated from red blood cells by centrifugation and frozen at -80°C until use. MB antigen was prepared by growing all 16 MB isolates on plates and then liquid media as described in detail above. Liquid MB isolate cultures were pooled, pelleted via centrifugation, washed with PBS, resuspended in protease inhibitor-containing buffer (Millipore Sigma), and sonicated on ice. Lysates were clarified by centrifugation (20,000 g x 10 min at 4°C), and protein concentration determined by BCA assay. MaxSorp 96-well plates were coated overnight at 4°C with 5 µg/mL MB antigen in carbonate-bicarbonate buffer (pH 9.6), washed with PBS–0.1% Tween-20, and blocked with 5% milk in PBS. Serum samples were diluted 1:200 (IgG) or 1:500 (IgA) in blocking buffer. After 2 h incubation with shaking at room temperature, plates were washed and incubated with HRP-conjugated anti-IgG (Charles River) or anti-IgA (Abcam ab97235) antibodies (1:5000). Nonspecific binding was established via detection of *Citrobacter rodentium* DBS100 antigen binding for each biological replicate, antigen and plate coating prepared as above. Detection was performed with TMB substrate, and reactions were stopped with 0.1 M H₂SO₄ before absorbance measurement using a calibrated plate reader.

#### IgA-SEQ

IgA-SEQ was performed as previously described^84,153^ with modifications. Fecal pellets were resuspended in 1 mL sterile cold PBS, homogenized by pipetting, and centrifuged at 100 × g for 10 min at 4°C. Supernatant was passed through a 70 µm cell strainer, and 100 µL of the filtrate was used per sample. Cells were washed twice in staining buffer (PBS + 1% BSA), pelleted at 8,000 × g for 5 min at 4°C, and incubated in blocking buffer (PBS + 1% BSA + 20% normal rat serum) on ice for 20 min. Bacteria were stained with PE-conjugated anti-mouse IgA (clone MA-6E1, eBioscience) or IgG1 isotype control (clone eBRG1, eBioscience) diluted 1:20 in blocking buffer (50 µL/well) for 30 min at 4 °C in the dark, followed by two washes in staining buffer. Cells were then incubated with SYTO BC stain (ThermoFisher, S34855; 1:1000 in blocking buffer) for 5 min at room temperature, pelleted, and resuspended in PBS + 1% BSA. Samples were sorted into IgA^+^ (SYTO^hi^IgA^+^) and IgA^-^ (SYTO^hi^IgA^-^) fractions using a BD Influx 2 Cell Sorter run with a bleach wash solution between individual samples. Sorted fractions, along with the remaining total unfractionated community, were extracted using the DNeasy Powersoil Pro Kit from Qiagen (cat 47014) as per manufacturer instruction and sent for 16S through UBC Biofactorial, as described above.

Enrichment across different fractions was defined as the relative abundance within the unsorted (total) fraction, compared to the relative abundance within a sorted (IgA-bound or IgA-unbound) fraction. IgA binding scores were calculated as previously described^84^. Briefly, the abundances in the IgA-bound and IgA-unbound fractions are considered conditional probabilities (i.e. the probability of event A given that B has occurred). Using Bayes’ theorem, it is possible to determine the posterior probability that a bacterium will be IgA-bound if it belongs to a given taxon. Specifically, the IgA+ and IgA- probabilities for a given taxa are calculated by dividing the direct estimate of the proportion of initial bacteria bound to IgA multiplied by the fraction of sorted bacteria in the IgA+ or IgA- gate respectively, then divided by the taxon abundances in the pre-sorted sample. The numerator is normalized to the total amount of that taxon in the original sample prior to sorting (PreSort) to make it comparable across taxa. Next, the log of the ratio of the IgA-bound divided by the IgA-unbound is taken to calculate the probability ratio. Finally, the probability ratio is divided by a scalar to bring all values to between –1 and 1, where a value of – 1 predicts 100% unbound and a value of 1 predicts 100% bound.

### Statistical analysis

Figure legends specify sample sizes and statistical tests. Where two groups were compared, a two-tailed nonparametric Mann-Whitney U-test was used, or an unpaired t-test where indicated in the figure captions. Where more than two groups were compared, a Kruskal-Wallis test with Dunn’s multiple comparisons test was used for non-parametric data, as detailed in figure captions. For timepoint data collected from independent samples, one-way ANOVA with Tukey’s multiple comparisons test was performed. Statistical analyses for flow cytometry were performed using GraphPad Prism (GraphPad Software, Version 10.4). The number of distinct butyrate-producing lineages was compared across groups by Kruskal-Wallis test followed by pairwise two-sided Wilcoxon rank-sum tests with Benjamini-Hochberg correction across the three comparisons. Exact p-values were computed, including in the presence of tied values. Bias-corrected differential abundance of butyrate-producing taxa in the 16S data was assessed using ANCOM-BC2 v2.14.0^45^ in R, and global and pairwise q-values are reported. Differential transcript abundance in the cecal metatranscriptome and differential gene expression in host tissue were assessed with DESeq2^140^ using the Wald test with Benjamini-Hochberg correction. Counts of differentially abundant butyrate biosynthesis genes per pathway are tallies of the genes passing that threshold; no statistical test was applied to the counts themselves. Correlations were assessed by Spearman rank correlation. Proteomics data were analysed with the Olink Analyze package in R, with PERMANOVA (999 permutations) performed using the vegan package^149^; individual serum cytokine concentrations were compared by Mann-Whitney test with Holm-Šídák correction. Mean values are denoted as mean ± SD, or mean ± SEM, as indicated in figure captions. Significance levels are marked as * (p < 0.05), ** (p < 0.01), *** (p < 0.001), and **** (p < 0.0001). A 0.05 < p < 0.1 significance value is printed on the corresponding plots and denotes a trend.

### Data availability

Previously published genomes and their original accession numbers are listed in **Table S1**. All other sequencing data for this study will be available upon publication.

### Code availability

Custom R and Python scripts used to summarise genome annotations, partition the pangenome, classify glycoside hydrolases by substrate, and perform the correlation and differential abundance analyses reported here are available from the corresponding authors on request.

## Author Contributions

DMP, SJP: Conceptualization, Methodology, Formal Analysis, Investigation, Data Curation, Writing -original draft, Writing -Review & Editing, Visualization

AS: Investigation, Methodology, Formal Analysis

MBP: Investigation, Formal Analysis, Visualization

JH: Methodology, Formal Analysis

CS: Investigation

GM: Formal Analysis

JHS: Investigation, Methodology

HG: Formal Analysis

EW: Investigation

CG: Investigation

KMN: Investigation

EAV: Resources, Supervision

WN: Conceptualization, Resources, Supervision, Funding acquisition

LCO, CT: Conceptualization, Resources, Writing -Review & Editing, Supervision, Project administration, Funding acquisition

## Acknowledgements

The authors acknowledge that the land we performed this research on is the traditional, ancestral, and unceded territory of the xwməθkwəy̓əm (Musqueam) Nation. The land it is situated on has always been a place of learning for the Musqueam people, who for millennia have passed on in their culture, history, and traditions from one generation to the next on this site. We encourage others to learn more about the native lands in which they live and work at https://native-land.ca/.

The authors acknowledge support from the W. Garfield Weston Foundation / Weston Family Microbiome Initiative (WESFAMFO 2021 & WESFAMO 2023 to CT, LCO), Canadian Institutes for Health Research (PJT-159458 & 186265 to LCO, PTT-190382 to CT), Genome BC (GIF-001 to CT), Genome BC (GISI-001 to CT, LO), Canada Tier 2 Research Chair, Quantitative Microbiota Biology for Health Applications (CRC-2022-00036, to CT), the MS Canada endMS Personnel Award program (SJP), the NSERC Doctoral Award (DP), 4-Year Fellowship (DP, SJP, AS, JYH, CS, HG), Canada Graduate Research Scholarship – Doctoral program (CGRS-D) through the Canadian Institutes of Health Research (CIHR) (JYH, CS, GM). We are grateful for assistance and excellent technical support from the teams at UBC SBME-Seq, Bio!, ubcFLOW, UBC Sequencing and Bioinformatics Consortium, Arc Sockeye; the veterinary and animal care staff in the Center for Disease Modelling; Natalia Carranza Garcia, Gaurav Patial, Sam Collins, Carlianne Dorman, and Negin Rahanjam in the UBC Gnotobiotic Facility; and to the Canadian Foundation for Innovation and the BC Knowledge Development Fund for their support of gnotobiotic animal modeling. Core facilities in the UBC Life Sciences Center (ubcFLOW, UBC GnotoCore) receive support from UBC GREx Biological Resilience Initiative. We are further grateful to the Vallance lab for assistance with goblet cell quantification.

## Declaration of Generative AI in Scientific Writing

During the preparation of this work, the authors used ChatGPT and Claude to edit the manuscript for improved readability. After using this tool/service, the authors reviewed and edited the content as needed and take full responsibility for the content of the publication.

