## Supplemental Figures and Legends for "Muribaculaceae colonize complex gut microbiotas and reshape host-microbiota interactions"

### Figure S1

**A**

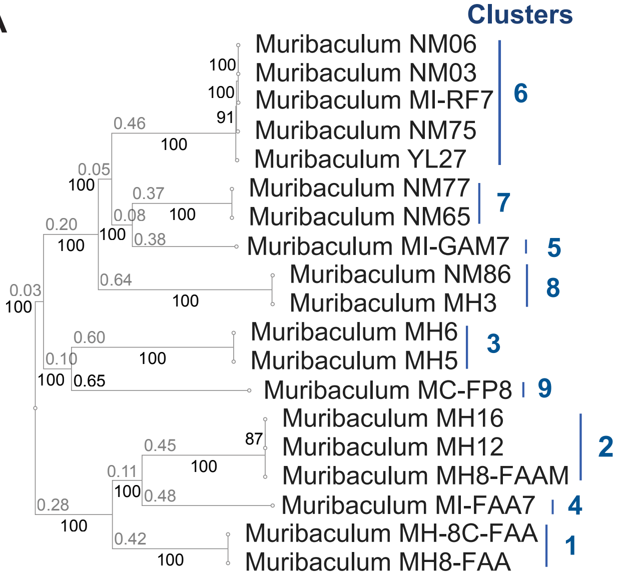


**B**

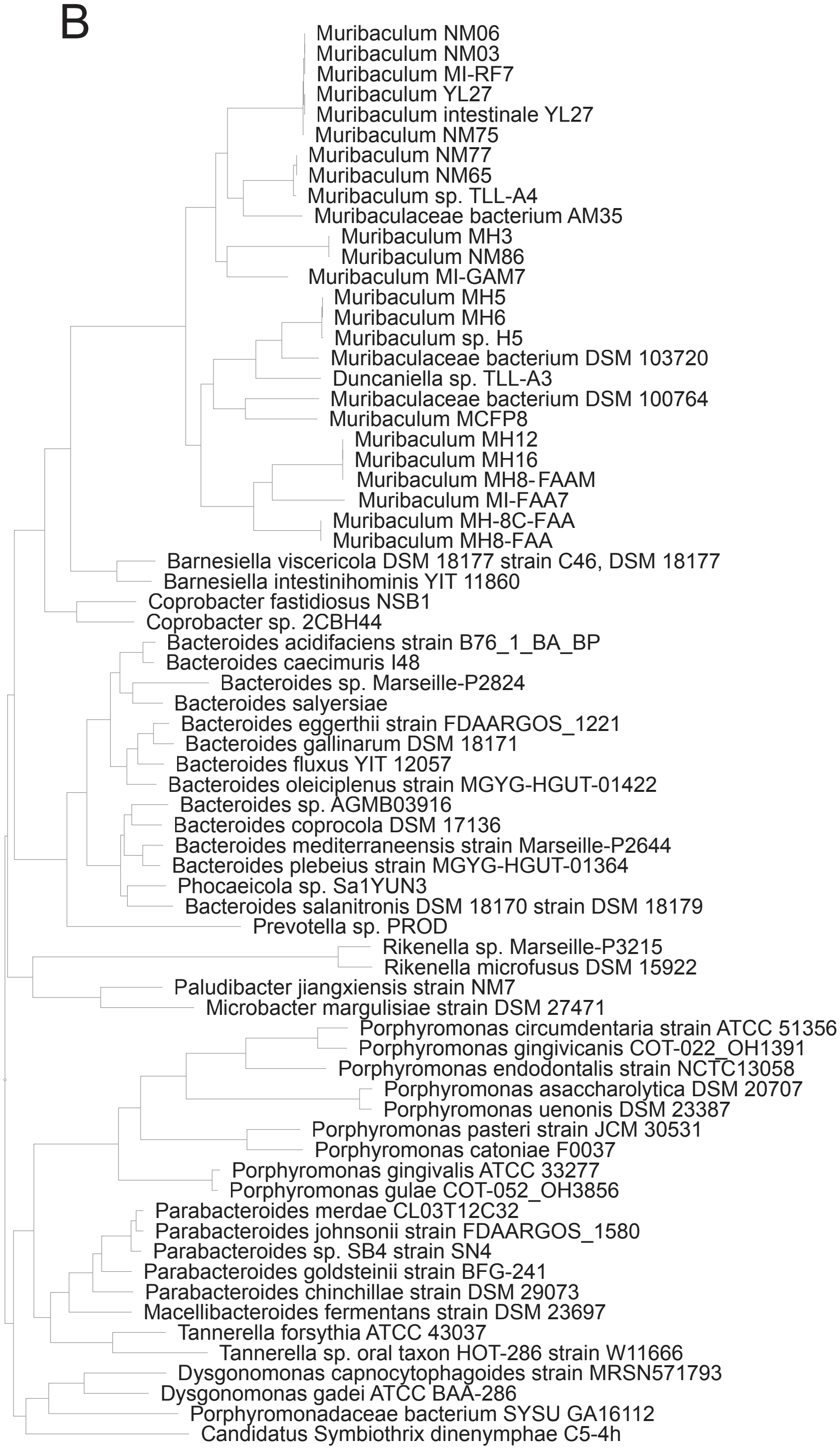


**C** Protein Family Analysis

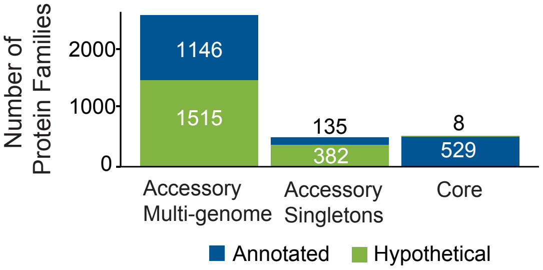


| Metric | Count | Annotated | Hypothetical |
|---|---|---|---|
| Total protein families | 3715 | 1945 | 1770 |
| Core (19/19) | 537 | 529 | 8 |
| Accessory (1−18/19) | 3178 | 1281 | 1897 |
| Multi−genome (2−18/19) | 2661 | 1146 | 1515 |
| Singletons (1/19) | 517 | 135 | 382 |

**D** Subsystem Analysis

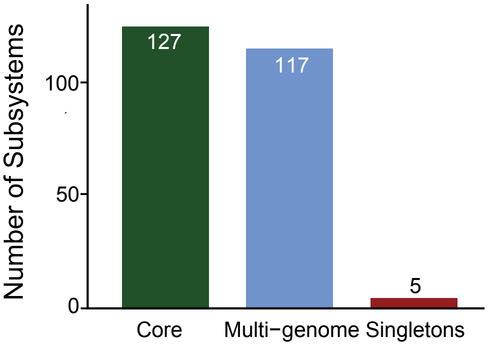


| Metric | Count |
|---|---|
| Total subsystems | 249 |
| Core (19/19) | 127 |
| Accessory (1−18/19) | 122 |
| Multi−genome (2−18/19) | 117 |
| Singletons (1/19) | 5 |

Singleton Subsystems (n=5)

| Genome | Subsystem |
|---|---|
| MI-FAA7 | Citrate lyase |
| MC-FP8 | L−fucose utilization |
| MI-FAA7 | Tolerance to colicin E2 and CreBC signal transduction |
| MH3 | IbrA and IbrB: co−activators of prophage gene expression |
| MI-FAA7 | Choline uptake and conversion to betaine clusters |

**E** Pathway Analysis

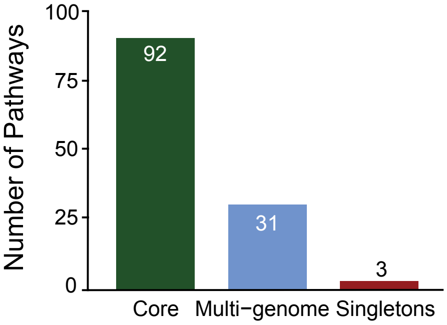


| Metric | Count |
|---|---|
| Total pathways | 126 |
| Core (19/19) | 92 |
| Accessory (1−18/19) | 34 |
| Multi−genome (2−18/19) | 31 |
| Singletons (1/19) | 3 |

### Figure S2

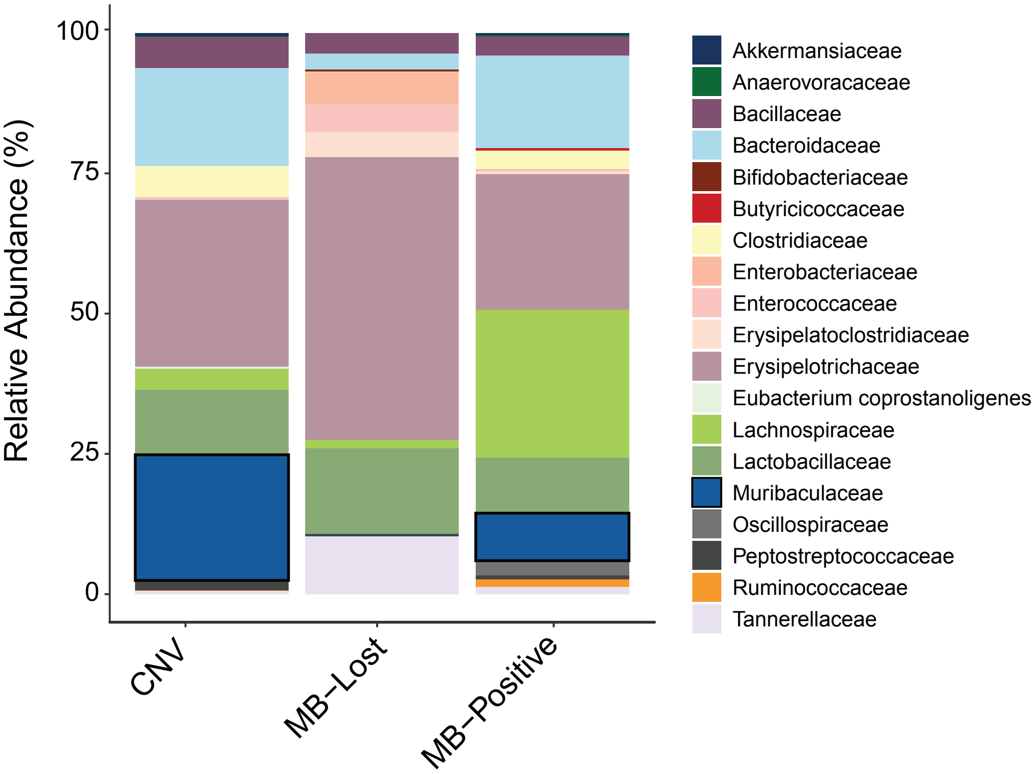

Relative Abundance (%)
100
75
50
25
0
CNV
MB−Lost
MB−Positive
Akkermansiaceae
Anaerovoracaceae
Bacillaceae
Bacteroidaceae
Bifidobacteriaceae
Butyricicoccaceae
Clostridiaceae
Enterobacteriaceae
Enterococcaceae
Erysipelatoclostridiaceae
Erysipelotrichaceae
Eubacterium coprostanoligenes
Lachnospiraceae
Lactobacillaceae
Muribaculaceae
Oscillospiraceae
Peptostreptococcaceae
Ruminococcaceae
Tannerellaceae

### Figure S3

**A**

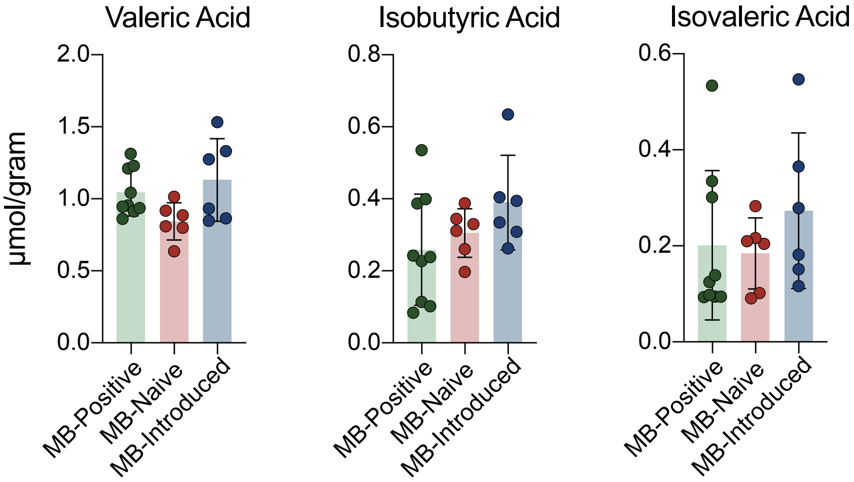


Valeric Acid
µmol/gram
2.0
1.5
1.0
0.5
0.0
MB-Positive
MB-Naive
MB-Introduced
Isobutyric Acid
0.8
0.6
0.4
0.2
0.0
MB-Positive
MB-Naive
MB-Introduced
Isovaleric Acid
0.6
0.4
0.2
0.0
MB-Positive
MB-Naive
MB-Introduced


**B**

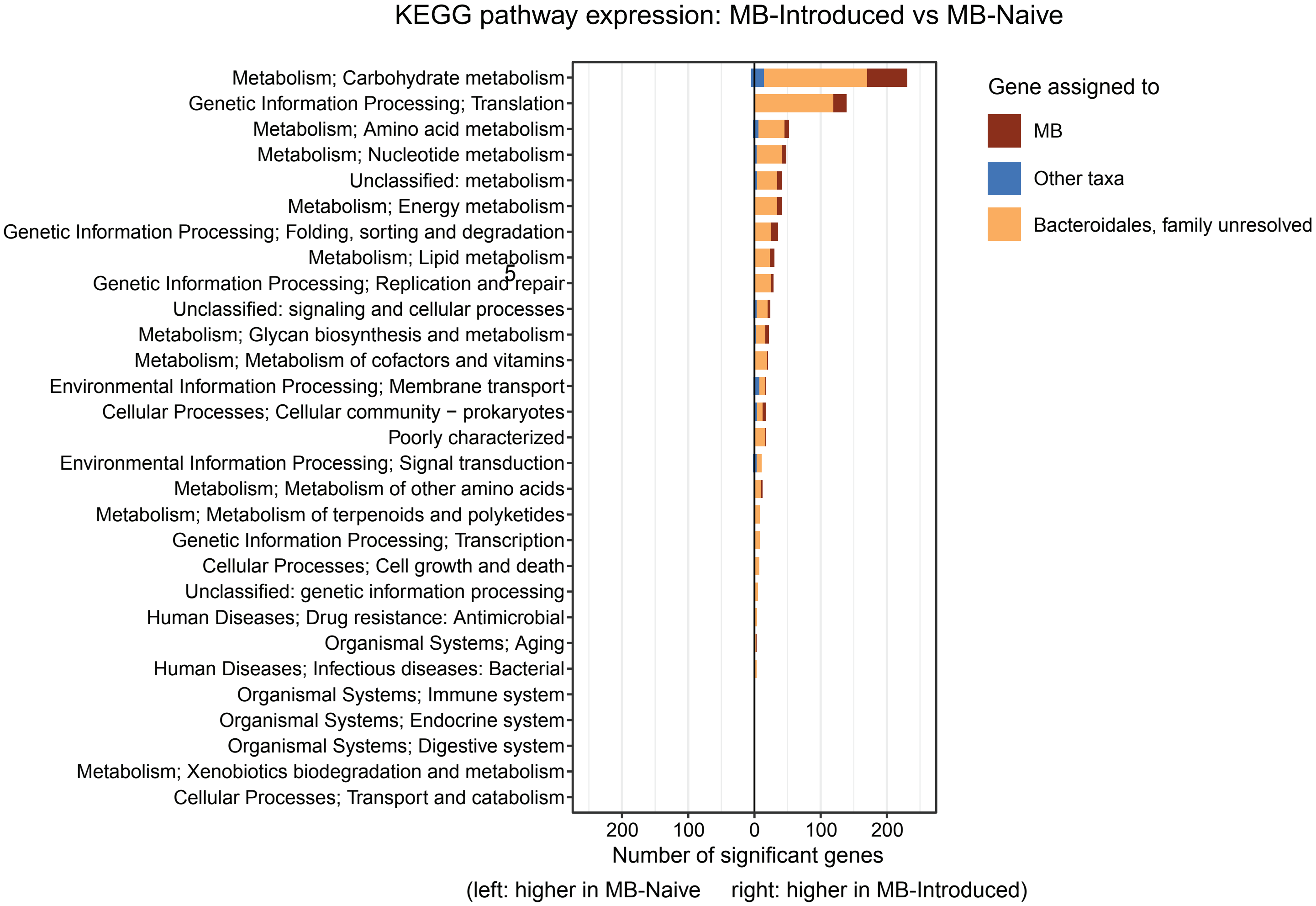


KEGG pathway expression: MB-Introduced vs MB-Naive
Metabolism; Carbohydrate metabolism
Genetic Information Processing; Translation
Metabolism; Amino acid metabolism
Metabolism; Nucleotide metabolism
Unclassified: metabolism
Metabolism; Energy metabolism
Genetic Information Processing; Folding, sorting and degradation
Metabolism; Lipid metabolism
Genetic Information Processing; Replication and repair
Unclassified: signaling and cellular processes
Metabolism; Glycan biosynthesis and metabolism
Metabolism; Metabolism of cofactors and vitamins
Environmental Information Processing; Membrane transport
Cellular Processes; Cellular community − prokaryotes
Poorly characterized
Environmental Information Processing; Signal transduction
Metabolism; Metabolism of other amino acids
Metabolism; Metabolism of terpenoids and polyketides
Genetic Information Processing; Transcription
Cellular Processes; Cell growth and death
Unclassified: genetic information processing
Human Diseases; Drug resistance: Antimicrobial
Organismal Systems; Aging
Human Diseases; Infectious diseases: Bacterial
Organismal Systems; Immune system
Organismal Systems; Endocrine system
Organismal Systems; Digestive system
Metabolism; Xenobiotics biodegradation and metabolism
Cellular Processes; Transport and catabolism
200
100
0
100
200
Number of significant genes
(left: higher in MB-Naive right: higher in MB-Introduced)
Gene assigned to
MB
Other taxa
Bacteroidales, family unresolved

### Figure S4

## A

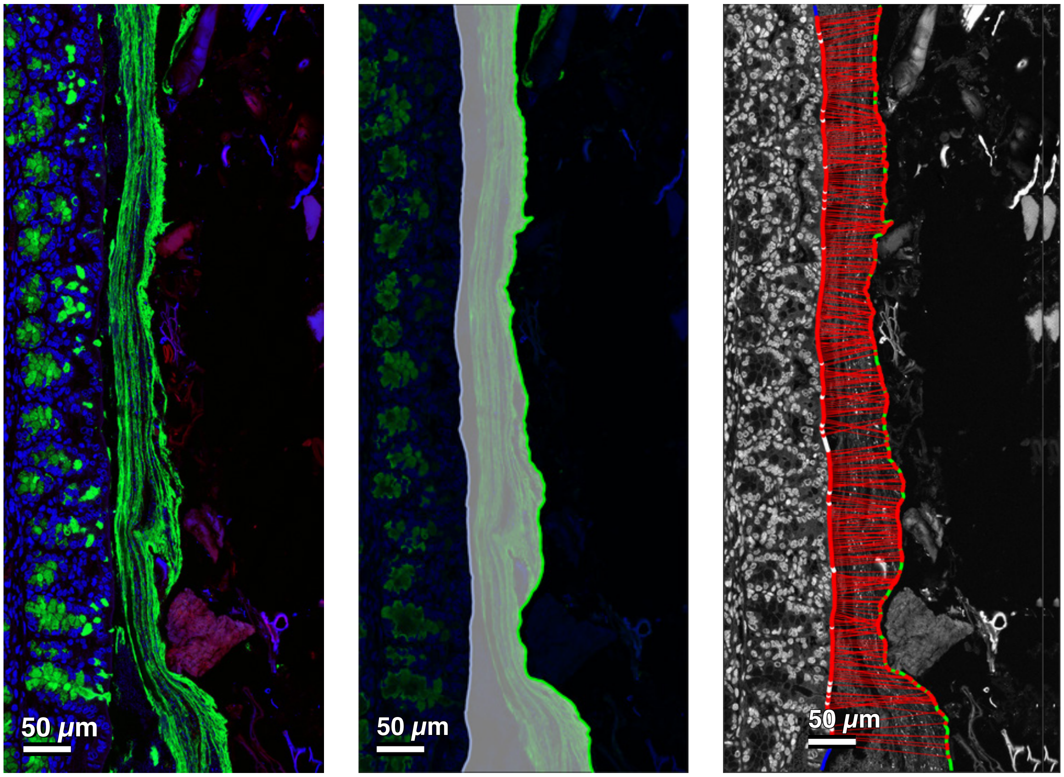


## B

CNV

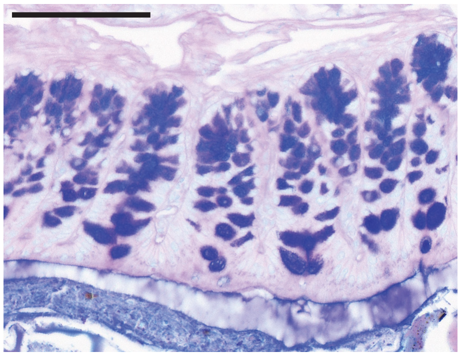

MB-Positive

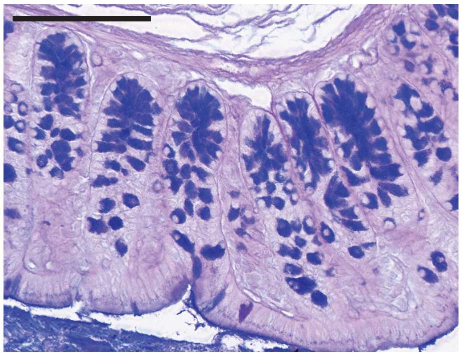

MB-Naive

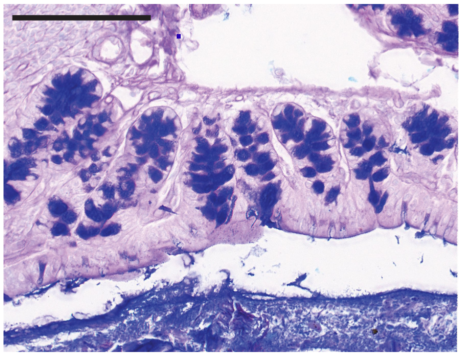

MB-Introduced

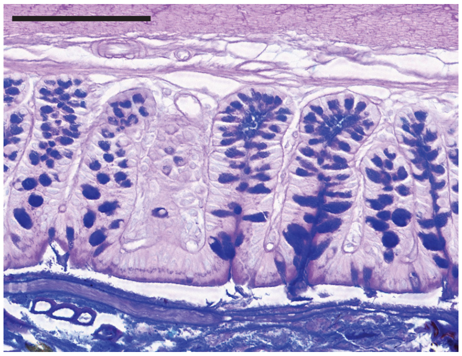

### Figure S5

**A**

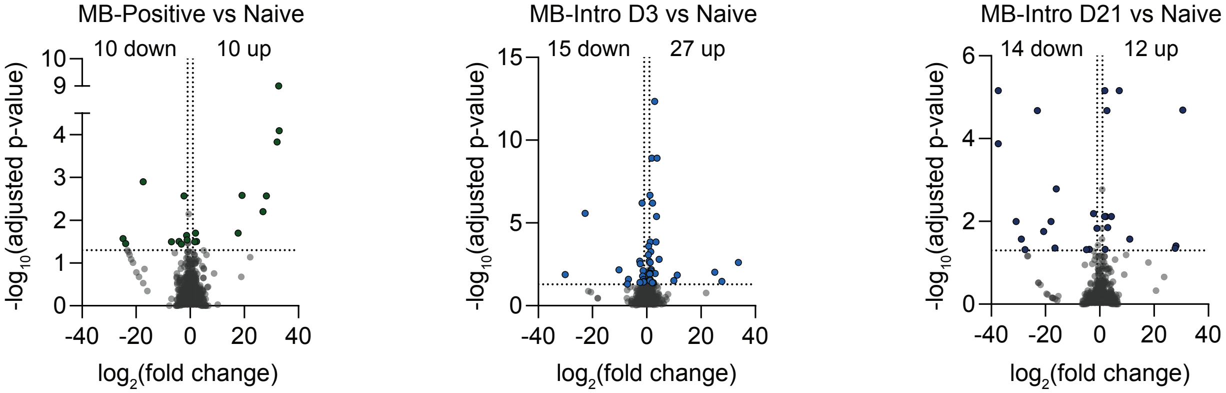


**B**

| DEGs | Ileum up | Ileum down | Colon up | Colon down |
|---|---|---|---|---|
| D3 Intro vs. Naive | 27 | 15 | 9 | 27 |
| D21 Intro vs. Naive | 12 | 14 | 5 | 10 |
| MB Positive vs. Naive | 10 | 10 | 34 | 38 |

**C**

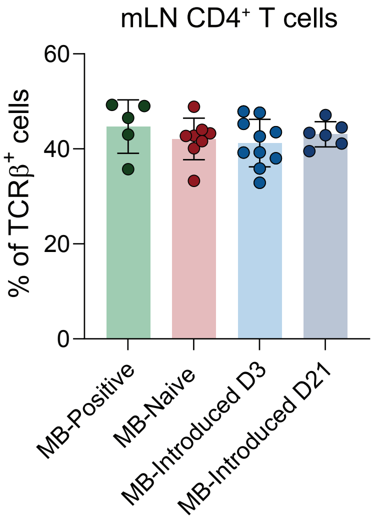


**D**

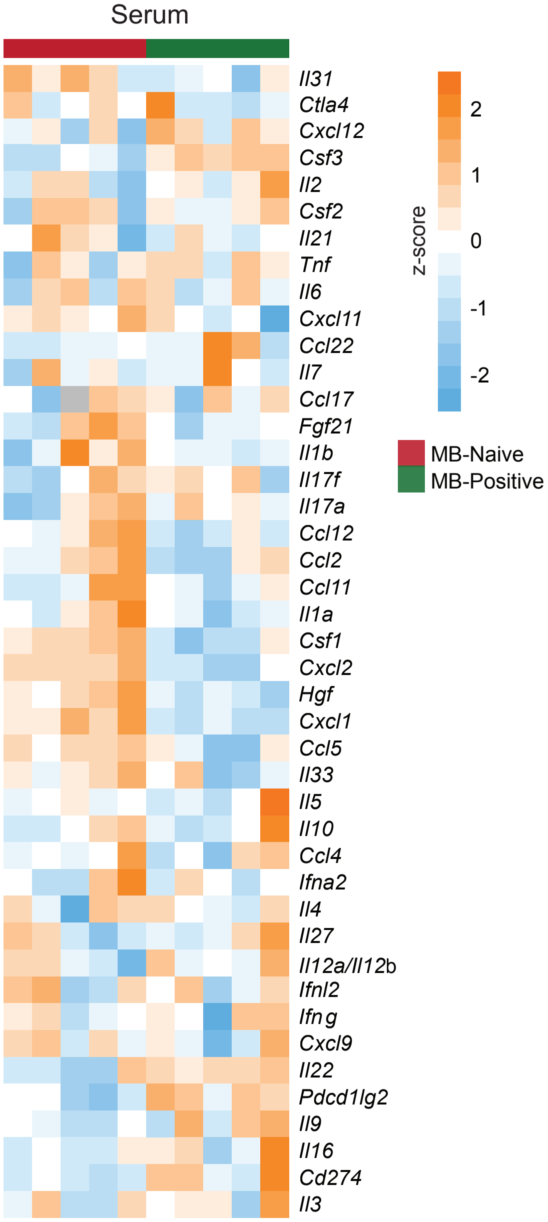

### Figure S6

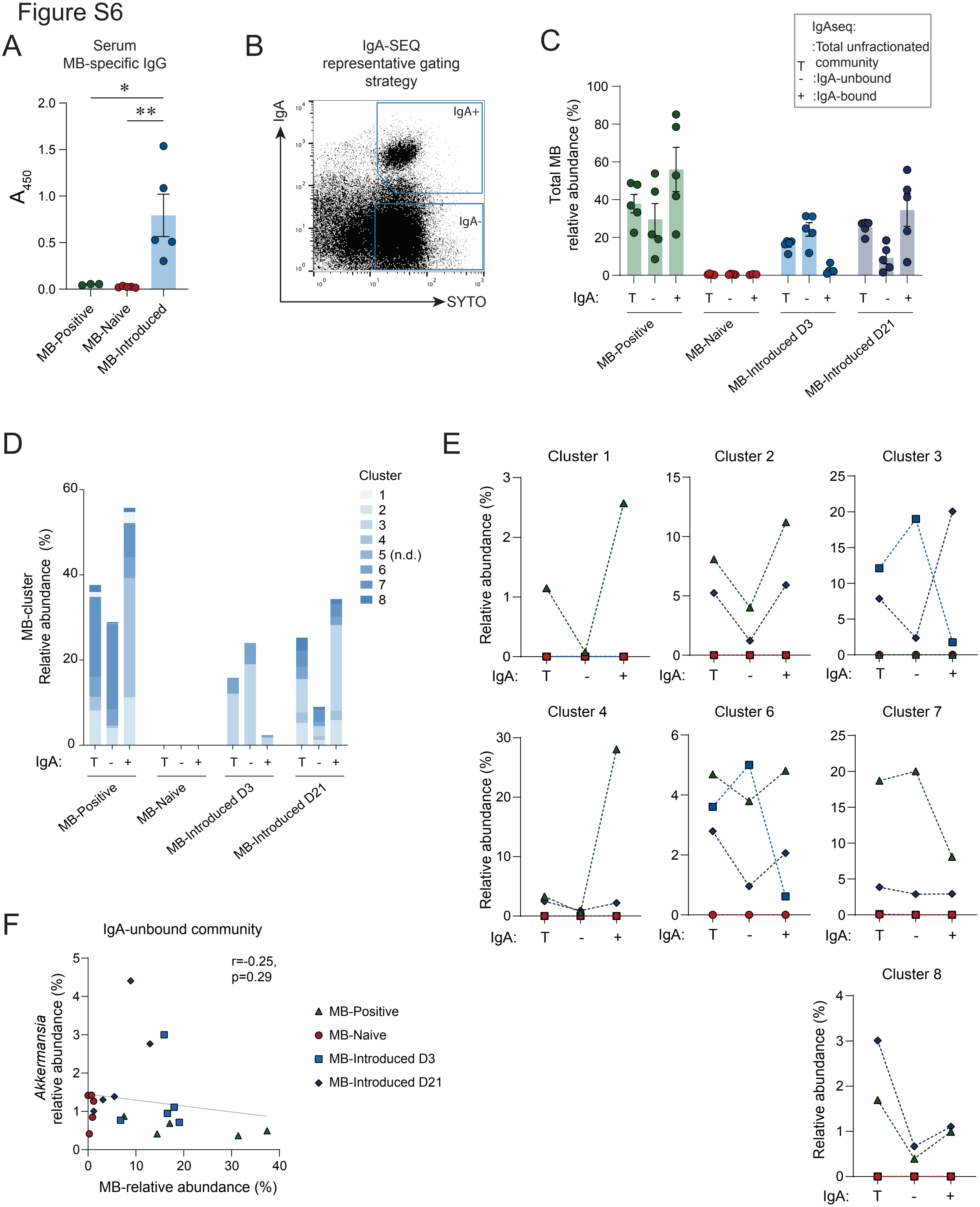


A
Serum
MB-specific IgG
*
**
$A_{450}$
2.0
1.5
1.0
0.5
0.0
MB-Positive
MB-Naive
MB-Introduced
B
IgA-SEQ
representative gating
strategy
IgA
$10^4$
$10^3$
$10^2$
$10^1$
$10^0$
IgA+
IgA-
$10^0$
$10^1$
$10^2$
$10^3$
SYTO
C
IgAseq:
T :Total unfractionated community
- :IgA-unbound
+ :IgA-bound
Total MB
relative abundance (%)
100
80
60
40
20
0
IgA: T - + T - + T - + T - +
MB-Positive
MB-Naive
MB-Introduced D3
MB-Introduced D21
D
MB-cluster
Relative abundance (%)
60
40
20
0
Cluster
1
2
3
4
5 (n.d.)
6
7
8
IgA: T - + T - + T - + T - +
MB-Positive
MB-Naive
MB-Introduced D3
MB-Introduced D21
E
Cluster 1
Relative abundance (%)
3
2
1
0
IgA: T - +
Cluster 2
15
10
5
0
IgA: T - +
Cluster 3
25
20
15
10
5
0
IgA: T - +
Cluster 4
Relative abundance (%)
30
20
10
0
IgA: T - +
Cluster 6
6
4
2
0
IgA: T - +
Cluster 7
25
20
15
10
5
0
IgA: T - +
Cluster 8
Relative abundance (%)
4
3
2
1
0
IgA: T - +
F
IgA-unbound community
r=-0.25,
p=0.29
*Akkermansia*
relative abundance (%)
5
4
3
2
1
0
0
10
20
30
40
MB-relative abundance (%)
MB-Positive
MB-Naive
MB-Introduced D3
MB-Introduced D21

### Supplemental Figure Legends

**Supplementary Figure 1. Cultured MB isolates exhibit conserved phylogenetic structure and core metabolic capacity with isolate-specific functional diversification.** (A) Phylogenetic tree of the 19 cultured MB isolates, with brackets indicating species-level clusters defined by a $\geq 95\%$ ANI threshold. The isolates resolved into nine closely related species-level clusters comprised of one to five isolates each. Node values indicate bootstrap support. (B) Phylogenetic comparison of the 19 MB isolates with the 50 most genetically similar reference genomes, identifying Barnesiellaceae as the closest family based on phylogenetic distance. (C) Pangenome analysis showing the distribution of core, accessory, multi-genome, and singleton protein families across the 19 isolates, separated into annotated and hypothetical families. Of 3,715 total protein families, 537 were core to all 19 isolates. (D) Subsystem and pathway analysis showing the distribution of core, multi-genome, and singleton subsystems and metabolic pathways across the isolate collection. Singleton subsystems and their associated isolates are indicated.

**Supplemental Figure 2. MB is selectively depleted from conventional mice with PEG treatment.** (A) Fecal bacterial family relative abundance in CNV, MB-Lost, and MB-Positive mice, showing depletion and re-establishment of MB (bold).

**Supplemental Figure 3. MB presence does not alter branched-chain or valeric fatty acid concentrations, and the metatranscriptional differences following MB introduction are largely attributable to MB itself.** (A) Cecal valeric, isobutyric, and isovaleric acid concentrations (µmol/gram) measured by GC-MS in MB-Positive, MB-Naive, and MB-Introduced mice. (B) Genes differentially abundant between MB-Introduced and MB-Naive mice (adjusted $p < 0.05$, $|\log_2 FC| > 2$) in the cecal metatranscriptome, annotated against KEGG pathways and shown as diverging bar charts. Bars extending right indicate genes higher in MB-Introduced mice and bars extending left indicate genes higher in MB-Naive mice. Bar length gives the number of significant genes in each pathway. (B) All significant genes collapsed to KEGG level 2, with each bar stacked by the taxonomic origin of the gene: Muribaculaceae, Bacteroidales that could not be resolved to family, and all other taxa. $n = 5$ mice per group.

**Supplemental Figure 4. Quantification of colonic mucus thickness and goblet cell staining.** (A) Representative example of the mucus thickness measurement. Left, FISH and confocal image of proximal colon stained with the EUB338 all-bacteria FISH probe (red), DAPI (blue), and lectin UEA I (green). Centre, the segmented mucus layer used for measurement. Right, the measurement grid applied perpendicular to the epithelial surface. Scale bars = 50 µm. (B) Representative images of proximal colon tissue from CNV, MB-Positive, MB-Naive, and MB-Introduced mice stained with Alcian blue. Scale bars = 100 µm.

**Supplemental Figure 5. MB presence alters serum cytokine expression with minimal gene expression changes at the site of colonization.** (A) Volcano plots of differential gene expression in ileal tissues isolated from MB-Positive, MB-Naïve, MB-Introduced mice at day 3 and 21 ($|\log_2 FC| > 1$, adjusted p-value $< 0.05$). The number of genes up- and down-regulated in each group relative to MB-Naive is labelled in each quadrant. (B) Counts of upregulated and downregulated genes differentially expressed between MB-Introduced mice (day 3, 21) and MB-Positive mice vs. MB-Naive in the ileum (left) or colon (right). (C) Quantified frequency of $TCR\beta^+$ $CD4^+$ T cells in the mLN. (D) Hierarchical clustering of all differentially expressed cytokines in serum from MB-

Positive vs. Naive mice. Statistics by one-way ANOVA with Tukey’s multiple comparisons test (A-D). n = 5 mice per group. Data collected from one independent experiment.

**Supplemental Figure 6. MB alters secretory IgG and IgA in the gut and serum.** (A) Absorbance readout of MB-specific serum IgG in MB-Naive and MB-Introduced mice at day 21 post-introduction. (B) Representative gating strategy of $IgA^{+}SYTO^{+}$ and $IgA^{-}SYTO^{+}$ cells representing IgA-bound and IgA-unbound communities, respectively. (C) Family-level relative abundance of individual MB-Positive, MB-Naive, and MB-Introduced mice at day 3 and day 21 within each IgA fraction (Total [T], IgA-, IgA+). (D) Cluster-specific MB relative abundance within pooled fractions from MB-Positive, MB-Naive, and MB-Introduced mice at day 3 and day 21 (E) Pooled MB relative abundance within each cluster compared between each IgA fraction (Total [T], IgA-, IgA+). (F) Pooled Clostridia relative abundance compared within each IgA fraction for individual mice (Total [T], IgA-, IgA+). (G) Negative correlation of the relative abundance of *Akkermansia* and MB in the IgA unbound fraction for each experimental group. Statistics by unpaired t-test (A) or Spearman's rank correlation (G). n = 5 mice/group (A-G). Data collected from one independent experiment. n.d. = not detected.
